# Closed-loop brain stimulation using model-guided navigation of vast search spaces

**DOI:** 10.64898/2026.12.06.770894

**Authors:** Yuki Minai, Joana Soldado-Magraner, Byron M. Yu, Matthew A. Smith

**Affiliations:** Neuroscience Institute, Carnegie Mellon University; Machine Learning Department, Carnegie Mellon University; Department of Biomedical Engineering, Carnegie Mellon University; Department of Electrical and Computer Engineering, Carnegie Mellon University; Center for the Neural Basis of Cognition

**Keywords:** rhesus macaque, neuromodulation, microstimulation, electrical stimulation

## Abstract

New brain stimulation technologies have enabled highly versatile perturbations, but we often lack a principled way to identify which of the myriad stimulation configurations could induce the desired brain activity state. Closed-loop brain stimulation methods aim to address this challenge, often through iterative feedback-driven search, but such approaches can be difficult to scale to large parameter spaces. Here, we introduce a model-guided closed-loop stimulation framework that navigates large stimulation parameter spaces by leveraging models that predict the neural responses induced by stimulation. The framework consists of three key components - response prediction, stimulation selection, and prediction update - that together enable model-guided configuration selection based on the predicted responses and adaptive refinement of stimulation configurations. Different design choices for each component allow the framework to be flexibly customized for different applications. We demonstrate one instantiation of this framework (OMiSO-san) using electrical microstimulation in non-human primates. In a setting with thousands of candidate stimulation configurations, OMiSO-san induced target activity states more accurately than a closed-loop stimulation method without predictive models. By efficiently navigating large stimulation parameter spaces, our framework enables precise neural control for basic neuroscience research and novel neuromodulation therapies.

---

Brain stimulation is an important tool for treating brain disorders [1–3] and for causally perturbing neural activity to understand brain function [4–8]. To influence brain function and behavior, a stimulation method should ideally be able to induce diverse neural activity patterns through different combinations of stimulation parameter values [9–13]. Developments in stimulation technologies have expanded the capabilities of brain stimulation tools. For example, modern stimulation systems can deliver stimulation across multiple locations while allowing flexible adjustment of stimulation parameters, including amplitude, frequency, and pulse width [14–16]. These capabilities create opportunities to manipulate neural activity with greater spatial and temporal precision, potentially enabling new approaches to investigating neural function [17–19] and developing therapeutic interventions [20–27]. However, these advances also introduce a new challenge: identifying a stimulation configuration that induces the desired neural activity among an increasingly large number (e.g., thousands) of possible stimulation parameter combinations.

One approach to identify stimulation parameters to induce the desired neural activity is to iteratively test stimulation configurations and use the resulting neural activity to guide future choices [28, 29]. Such closed-loop stimulation frameworks can be effective when the number of possible configurations is small enough to test a substantial fraction of them [28]. However, as the number of possible configurations increases — for example, by stimulating at multiple locations — this approach becomes challenging. Iteratively exploring the multitude of configurations may become impractical, whereas focusing exploration on a limited number of configurations may identify a sub-optimal configuration that is unable to induce the desired neural activity.

A promising approach to this challenge is to leverage models that predict neural responses induced by stimulation [30–34]. This approach can yield stimulation configurations that achieve a target neural state without testing all possible configurations. Previous work using model-based response predictions has focused on settings with limited stimulation parameter spaces [30, 32]. Other approaches consider larger stimulation parameter spaces, and rely on predictive models that are trained using stimulation-response samples collected at the beginning of each closed-loop stimulation session [31, 34, 35]. Because these models are trained using limited session-specific samples, they require simple model architectures, making it challenging to learn complex stimulation-response relationships. As new stimulation technologies continue to expand the number and diversity of possible stimulation configurations, developing a customizable model-guided stimulation framework that can capture complex stimulation-response relationships and navigate large stimulation parameter spaces becomes increasingly important.

In this work, we designed a closed-loop stimulation framework to navigate vast stimulation parameter spaces by leveraging models capable of learning complex stimulation-response relationships. Our framework consists of three key components: i) response prediction, ii) stimulation selection, and iii) prediction update. Response prediction uses a stimulation-response model trained on multi-session data to capture the complex relationship between stimulation configurations and induced neural responses, including configurations that have not yet been tested. Guided by these predictions, stimulation selection identifies a stimulation configuration to test. The newly observed stimulation-response samples are then used to update the model, which in turn guides the selection of subsequent stimulation configurations. Different design choices for these three components enable the framework to be flexibly customized for individual applications. Taken together, our framework provides a foundation for targeted neural interventions by enabling the exploration of larger stimulation parameter spaces than previously possible for both basic neuroscience and clinical applications. In the following sections, we first introduce our model-guided closed-loop stimulation framework and its three components. We then demonstrate its capability to control neural activity through closed-loop brain stimulation experiments in a non-human primate. Finally, we outline design strategies for customizing the framework for different applications.

## Results

### A model-guided closed-loop stimulation framework for vast parameter search spaces

One way to stimulate the brain is to apply an electrical current using implanted electrodes (Fig. 1A, left). Different stimulation parameters, such as the location of the stimulating electrode (Fig. 1A, orange cells within the electrode array), induce different population activity patterns (i.e., neural states, Fig. 1A, right, dots). Expanding the number of possible stimulation configurations, for example by stimulating multiple electrodes at the same time, increases the diversity of neural activity that can be induced. This increases the likelihood that there exists a stimulation configuration (Fig. 1A, right, red boxed electrode array) that accurately induces a desired target state (Fig. 1A, right, red-boxed electrode array and red star). However, a key challenge is that the number of possible stimulation configurations can far exceed experimental limitations. For example, selecting multiple electrodes from an 8×8 Utah array yields 2,016 pairs, 41,664 triplets, etc. As the number of stimulation electrodes increases, the total number of combinations outpaces our ability to use iterative trial-and-error search.

**Fig. 1:**
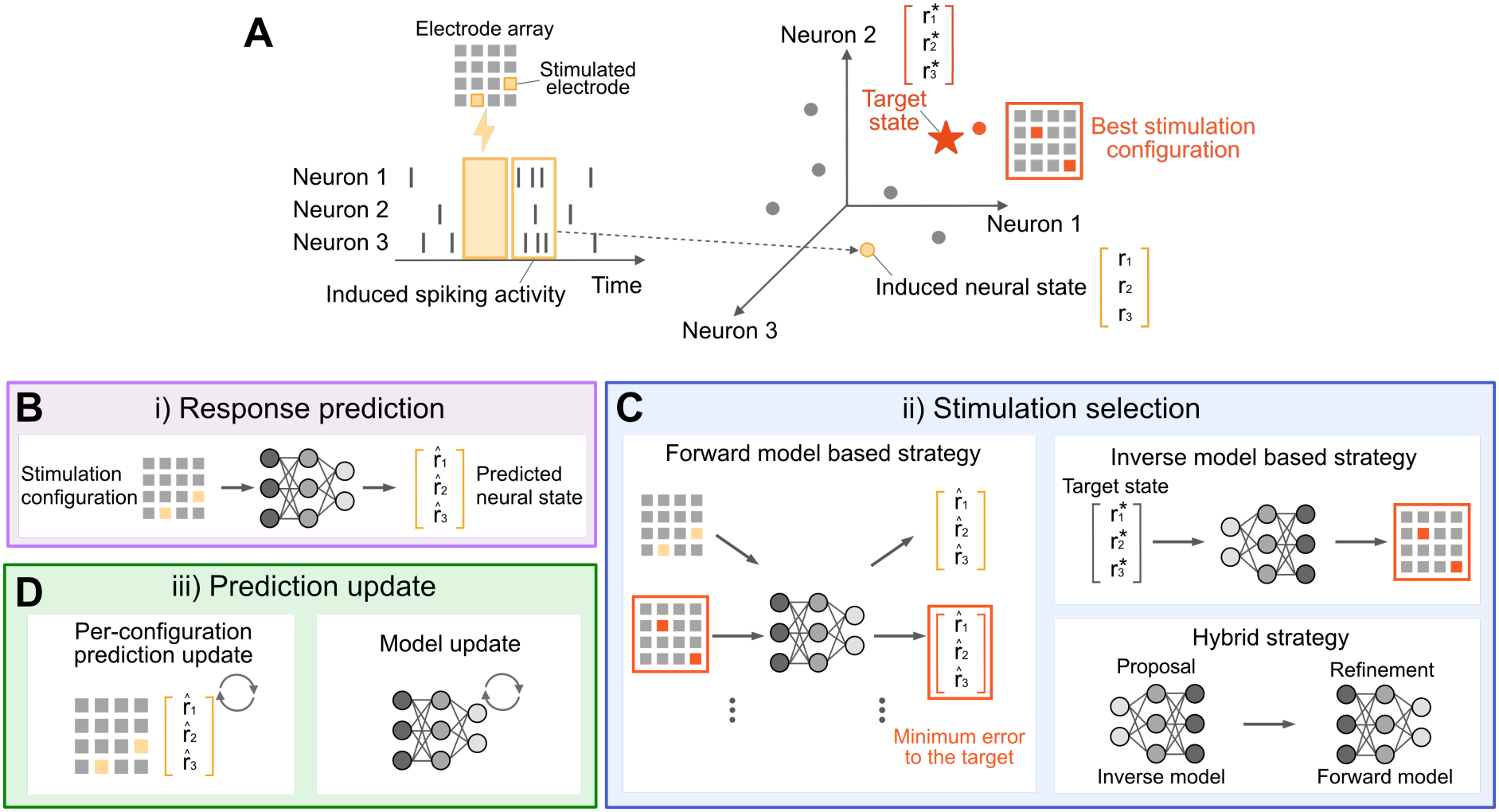
Model-guided closed-loop stimulation framework overview. (A) Using brain stimulation to drive a neural state to a specified target state. The gray grid represents an electrode array, where the stimulated electrodes are indicated by orange cells. Stimulation with this combination of electrodes induces the spiking activity of a population of neurons (left, raster plot), which defines the induced neural state (right, orange dot). Different combinations of stimulated electrodes induce different neural states (right, gray dots). The goal of the framework is to identify the best stimulation configuration (red boxed grid) among a large number of candidates to induce a neural state (red dot) as close as possible to the target (red star). (B) The first component of the framework, response prediction, leverages a predictive model (network icon at the center) that receives the stimulation configuration as input and outputs the predicted neural state. (C) The second component, stimulation selection, involves different strategies to choose a single stimulation configuration based on response predictions. The forward model-based strategy (left) chooses a configuration by evaluating all possible stimulation configurations and finding the one that minimizes the error to the target state. The inverse model-based strategy (top right) uses a model that receives a target state and directly outputs a predicted best stimulation configuration. The hybrid strategy (bottom right) uses the inverse model to propose promising candidate configurations and then uses the forward model to refine the selection. (D) The third component, prediction update, adaptively refines the response prediction and stimulation selection during closed-loop stimulation. This can be achieved either by updating the predicted response for each configuration independently (left) or updating the model(s) (right) during closed-loop stimulation.

In this work, we designed a model-guided closed-loop brain stimulation framework to navigate large stimulation parameter spaces by leveraging model-based predictions of stimulation-induced neural states. The framework consists of three interacting components: response prediction, stimulation selection, and prediction update. The response prediction (Fig. 1B, purple box) uses a stimulation-response prediction model (termed a forward model) to predict neural responses for all possible stimulation configurations from a limited number of stimulation-response samples. Using the trained forward model, we can also train an inverse model that predicts a stimulation configuration expected to induce a desired target state. The stimulation selection (Fig. 1C, blue box) determines which configuration to apply within the limited computation time available during each closed-loop stimulation trial. This selection is guided by the forward model and/or inverse model. The prediction update (Fig. 1D, green box) incorporates newly collected stimulation-response samples to refine response prediction and stimulation selection during closed-loop stimulation. It does so by updating response predictions per configuration (Fig. 1D, left), such as by updating individual entries in a lookup table of predicted responses, as in [33]. Alternatively, it can update the predictive model itself (Fig. 1D, right). Together, these components define a flexible framework that can be customized for different scientific or clinical objectives, available computational resources, and experimental constraints.

### OMiSO-san can induce target neural states by selecting a stimulation configuration from many possibilities

To demonstrate the advantages of a model-guided closed-loop stimulation framework, we conducted closed-loop electrical microstimulation (*µ*Stim) experiments in a non-human primate implanted with a Utah array in prefrontal cortex (PFC) (Fig. 2A, top). In each experimental session, the monkey performed a memory-guided saccade task while *µ*Stim was delivered to a pair of electrodes during the memory period. Using spiking activity recorded from a population of neurons on the stimulated array (Fig. 2A, middle), we identified a latent space using Factor Analysis (FA) and evaluated neural activity within this latent space (Fig. 2A, bottom; Fig. S1). We refer to this representation of neural activity as the “neural state”. After evaluating the pre-*µ*Stim states over five time bins (Fig. 2A, bottom, gray filled dots), a *µ*Stim configuration was selected to drive the post-*µ*Stim state toward one of four pre-defined target states for that session within the latent space (Fig. 2A, bottom, red star).

**Fig. 2:**
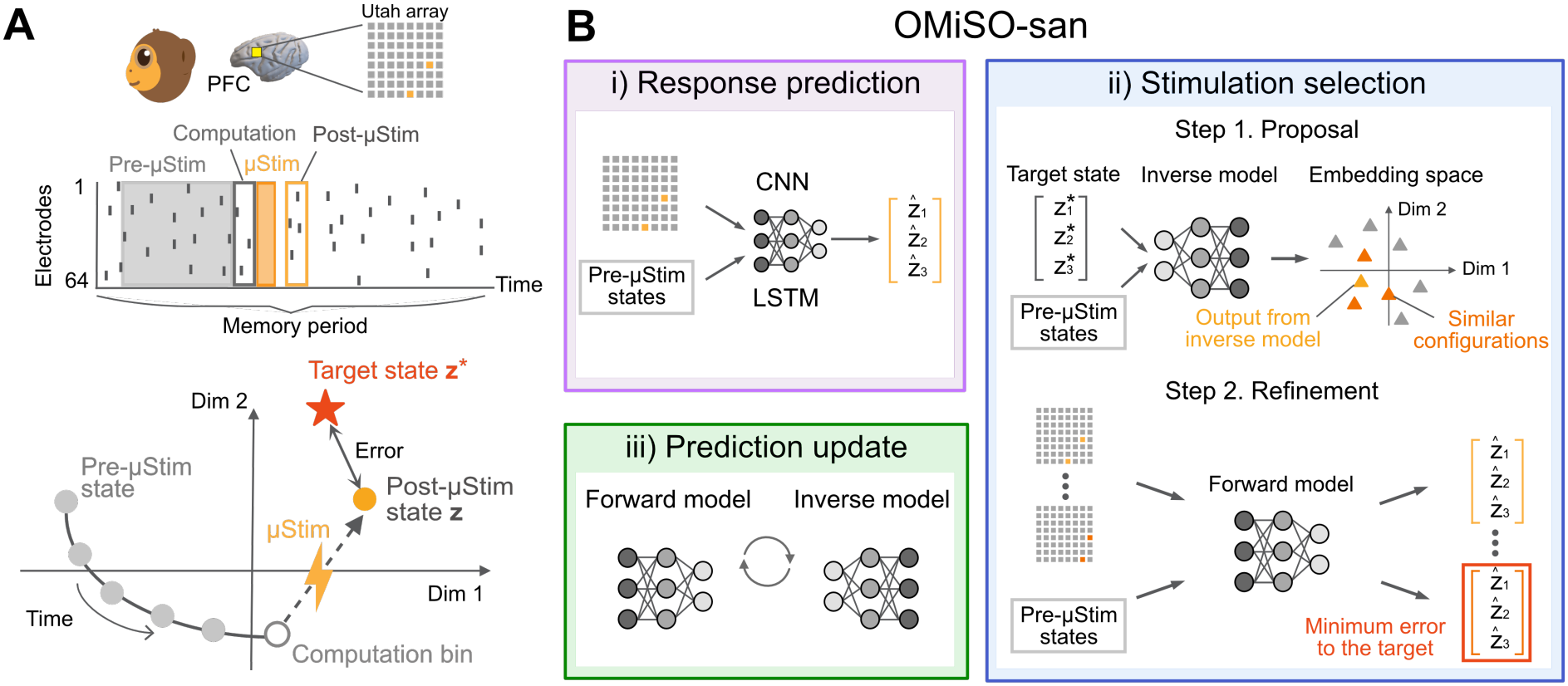
OMiSO-san overview. (A) Experimental setup. Top: The monkey was implanted with a multi-electrode array in PFC (area 8Ar). The same array was used for both stimulation and recording. During closed-loop stimulation, OMiSO-san chose pairs of electrodes for *µ*Stim. Middle: While the monkey was performing a memory-guided saccade task, spiking activity was recorded from around 64 electrodes. Pre-*µ*Stim neural activity (gray bar) was recorded over five consecutive 50 ms bins during the memory period. During the 50 ms computation period (gray unfilled bar), the closed-loop stimulation system selected a *µ*Stim configuration, which was then applied for 40 ms (orange bar). Post-*µ*Stim neural activity (orange unfilled bar) was measured starting 10 ms after *µ*Stim offset to avoid *µ*Stim artifacts. Bottom: Neural population activity, including pre-*µ*Stim states (gray filled dots) and the post-*µ*Stim state (orange dot), was projected into a low-dimensional latent space identified using FA. The target state for closed-loop stimulation (red star) was defined in this latent space. The L1 error between the target state and the post-*µ*Stim state induced by the selected *µ*Stim configuration during the computation bin (gray unfilled dot) was also calculated in the latent space. (B) Overview of OMiSO-san. Top left: OMiSO-san uses a CNN and LSTM based architecture for response prediction, which takes the stimulation electrode locations (orange cells in the array grid) and pre-*µ*Stim neural states (gray box) as inputs, and outputs a predicted post-*µ*Stim latent state 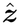. Right: OMiSO-san uses a hybrid stimulation selection strategy. The output from the inverse model (light orange triangle) is used to extract similar *µ*Stim configurations (dark orange triangles) based on their distance within the *µ*Stim configuration embedding space. These candidate configurations (grids representing the candidate *µ*Stim configurations) are then evaluated using the forward model to select the configuration expected to minimize the error to the target state. Bottom left: During closed-loop stimulation, OMiSO-san adaptively updates the forward and inverse models using newly collected stimulation-response samples.

For this application, we developed one instantiation of the model-guided closed-loop stimulation framework, OMiSO-san (Online MicroStimulation Optimization-san, where “san” means three in Japanese, referring to the integration of the three key components). OMiSO-san is designed to induce a target state by adaptively changing the stimulated electrode locations within an electrode array. For the response prediction, OMiSO-san trains a forward model from stimulation-response samples collected from the same subject across multiple sessions prior to the closed-loop stimulation sessions (Fig. 2B, purple box). This model is based on a Convolutional Neural Network (CNN) and Long Short-Term Memory (LSTM) Network (Fig. S2A). The model takes the stimulated electrode locations and pre-*µ*Stim neural state as inputs and outputs a predicted post-*µ*Stim neural state. Incorporation of knowledge of the pre-*µ*Stim state of the brain can improve the accuracy of stimulation response prediction [36], since the impact of neural stimulation depends on the brain state when stimulation is delivered. The trained forward model is also used to train the inverse model, which outputs the predicted *µ*Stim configuration to induce the target state. For the stimulation selection, OMiSO-san uses a hybrid strategy (Fig. 2B, blue box). With this strategy, output from the inverse model (Fig. S2, Stimulation-response inverse model) is first used to propose *µ*Stim configurations that are promising to induce the target state. The forward model then refines the selection by evaluating those proposed configurations to select the one predicted to minimize the error to the target state. For the prediction update, OMiSO-san updates the forward and inverse models during closed-loop stimulation (Fig. 2B, green box). The updated models are then used for subsequent response prediction and stimulation selection.

We compared OMiSO-san’s performance to that of three benchmark methods. The first, “No-*µ*Stim”, involved trials with no *µ*Stim and served as a benchmark to assess whether OMiSO-san induced activity closer to the target state than via natural activity fluctuations. The second, “Open-loop”, represents a common method used in clinical settings, where a *µ*Stim configuration identified as effective during an initial exploration period is constantly applied afterward [37]. The third, “Closed-loop without model”, also begins with the same initial exploration period. However, unlike the Open-loop method, it continuously updates which configuration is applied through trial-and-error during the session. Note that the “Open-loop” and the “Closed-loop without model” methods relied on approximately 300 stimulation-response samples collected during the initial exploration period of the current session for initialization. In contrast, “Closed-loop with model” (i.e., OMiSO-san) was kept at a disadvantage and started closed-loop stimulation without requiring those samples, using the prediction models trained from previous sessions. Our evaluation included only the closed-loop stimulation trials which started after the initial exploration period.

For an example set of target states, OMiSO-san induced neural states that were closer to each target than those induced by the benchmark methods (Fig. 3A, colored dots closer to the star of corresponding color). Across 19 sessions (11,127 trials) spanning three different sets of target states, OMiSO-san achieved smaller errors to the target states than benchmark methods (Fig. 3B, Wilcoxon signed-rank tests, all *p <* 0.001; Fig. S3). This was true from the beginning to the end of the experimental sessions (Fig. S4). To achieve this performance, OMiSO-san updated the selection of *µ*Stim configurations over trials by adapting the forward and inverse models throughout the session (Fig. S5). The *µ*Stim electrodes selected by OMiSO-san for each target state differed from those selected by the benchmark methods (Fig. S5), indicating that the improved performance was achieved by identifying *µ*Stim configurations that more accurately induced the target states than the benchmark methods. Together, these results demonstrate the advantages of a model-guided closed-loop stimulation framework for selecting stimulation configurations to accurately induce desired target states.

**Fig. 3:**
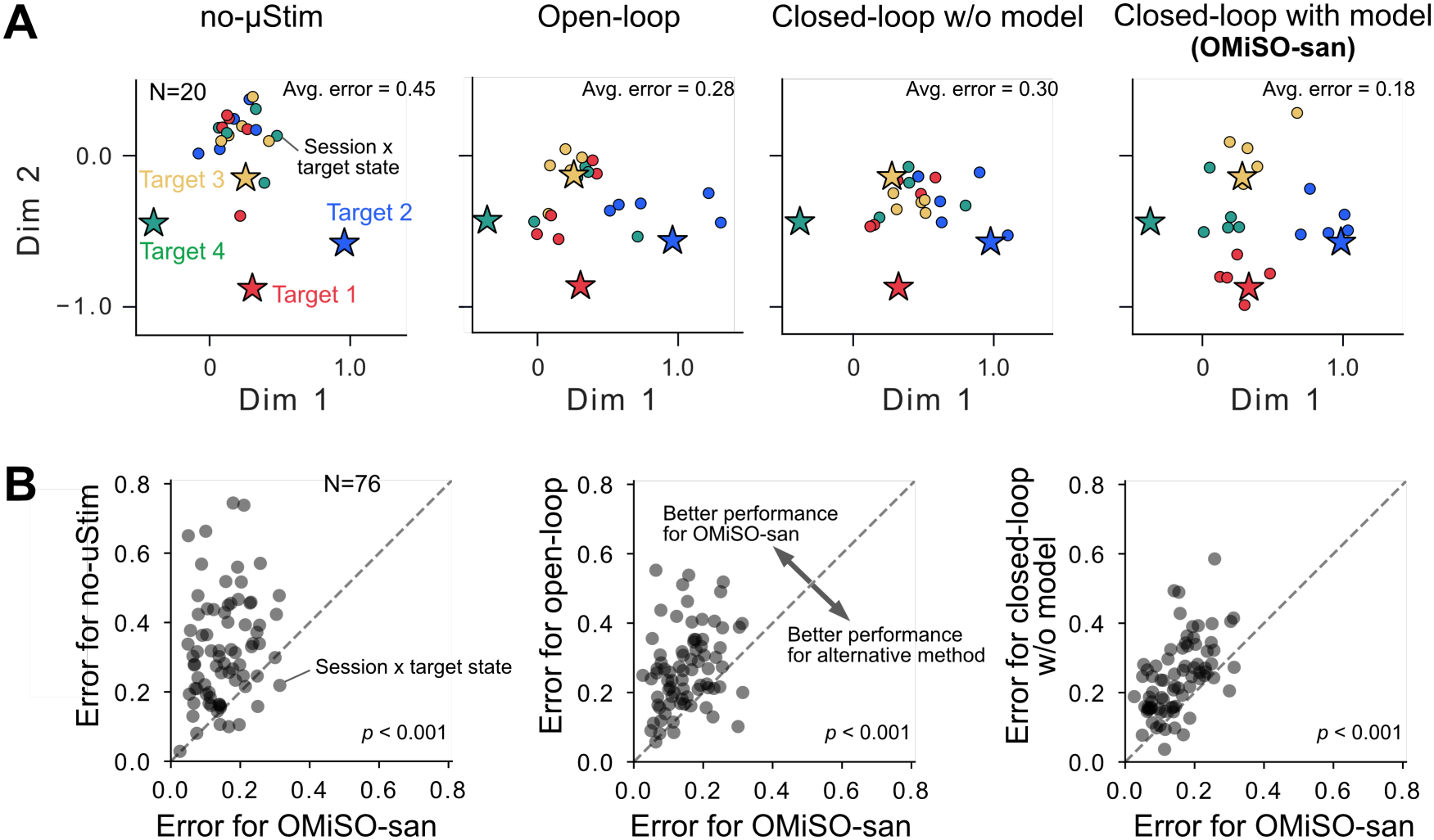
Performance of OMiSO-san in closed-loop brain stimulation experiments. (A) OMiSO-san induced the neural states closer to target states than the benchmark methods for the example target states. Stars indicate the four target states used across five experimental sessions. The target states were defined within the top three latent dimensions capturing the greatest variance shared among the recorded neurons (for visualization, only the top two dimensions are shown). Each dot represents the trial-averaged neural state induced by stimulating a pair of electrodes chosen by the indicated method within a single session, with colors corresponding to the target states. Within each session, trials for different methods and target states were interleaved to ensure that differences in performance could not be attributed to temporal drift in neural states. Numbers at the top left of each panel indicate the average L1 error (a.u.) between each induced state and the corresponding target state computed in the 3-d latent space. (B) OMiSO-san achieved smaller errors to the target states than the benchmark methods across the 19 experimental sessions. Each dot represents L1 error between each trial-averaged induced state and the corresponding target state within each session. The analysis includes all 19 experimental sessions performed in this study, each involving four target states (N = 76; 19 sessions × 4 target states). Each panel compares the error achieved by OMiSO-san (horizontal axis) with each of one of the three benchmark methods (vertical axis). Dots above the diagonal indicate lower errors for OMiSO-san than for the corresponding benchmark method.

### Response prediction: Capturing structure in the stimulation-response relationship

Leveraging the advantages of a model-guided closed-loop stimulation framework requires careful design of each key component, with response prediction being fundamental because inaccurate predictions directly lead to inaccurate stimulation selection. To accurately predict neural responses, a model must be trained with sufficient stimulation-response samples to learn the mapping between them. However, when the number of possible stimulation configurations is large, only a small subset of them can be tested experimentally (Fig. 4A, left). Therefore, the prediction model needs to capture the underlying structure of the stimulation-response relationship to generalize to untested stimulation configurations from a limited number of stimulation-response samples (Fig. 4A, right). We consider two strategies: (1) learning transferable stimulation-response structure from other subjects, and (2) incorporating prior knowledge about the stimulation-response relationship into the model architecture.

**Fig. 4:**
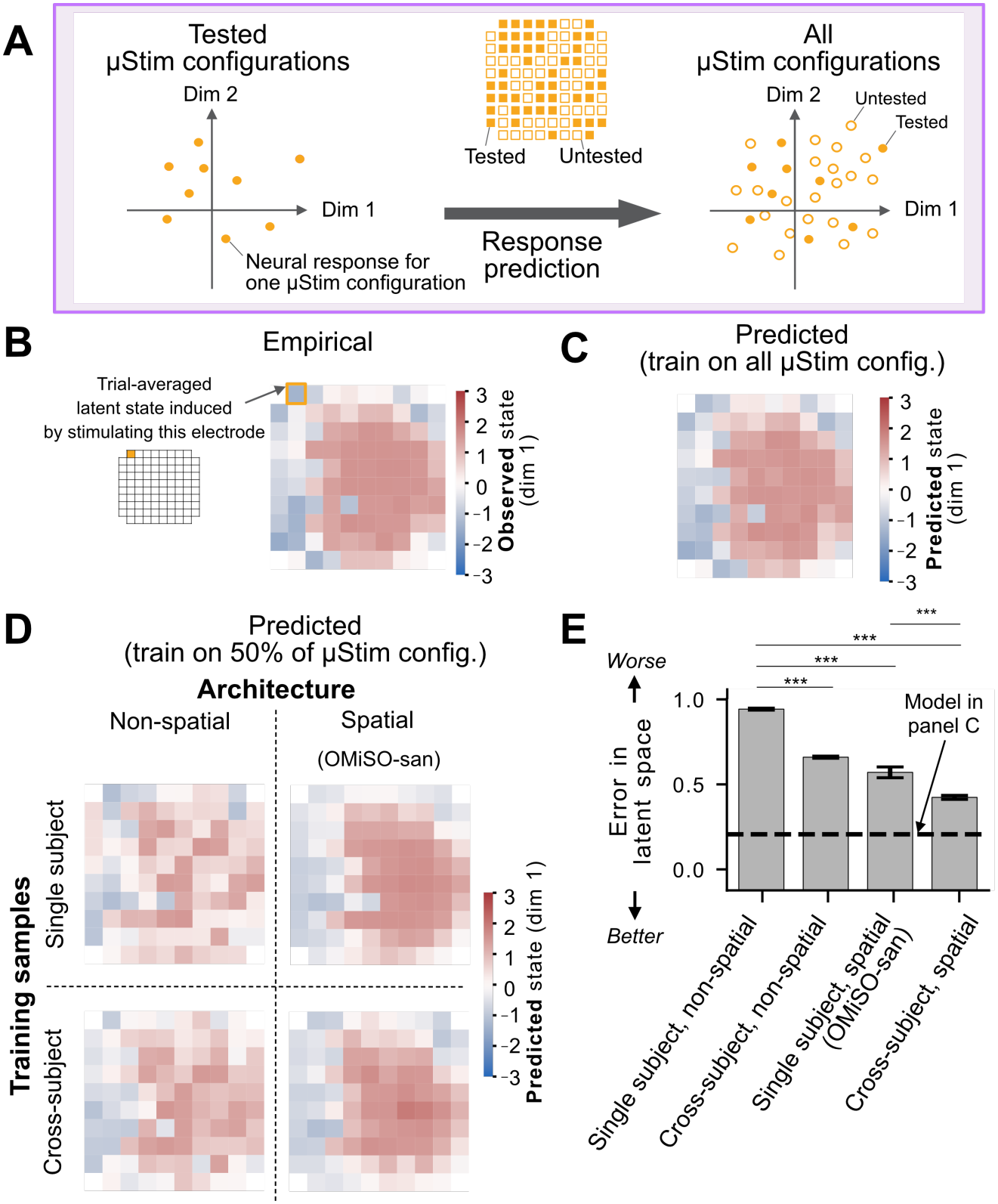
Design approaches for response prediction. (A) Illustration of response prediction generalization to untested configurations. Only a limited number of stimulation-response samples (filled orange dots on the left) can typically be collected from a single subject. By training a stimulation-response predictive model, we aim to predict neural responses for all possible configurations (including filled and unfilled orange dots on the right). The array grid at the top center indicates the single stimulation electrodes tested (filled orange squares) and untested (unfilled orange squares), which were randomly assigned for the analysis. (B) Trial-averaged neural responses along FA dim 1 induced by stimulating each individual electrode in a 96-electrode array in one experimental session. The orange outline indicates the trial-averaged neural response to stimulating the electrode in the corresponding array location shown in orange on the left. (C) Array grid of predicted neural responses by a non-spatial model trained on all stimulation electrodes. (D) Array grids of predicted neural responses by four different models trained on 50% of stimulation electrodes (filled orange squares in panel A’s grid). Each grid shows predictions from one of four models, representing all combinations of training sample (single-subject or cross-subject) and model architecture (non-spatial or spatial). (E) L1 prediction error in latent neural space for untested configurations by each model. The dashed line indicates an idealized benchmark with a model trained on all stimulation electrodes (shown in panel C). Error bars indicate standard error across 50 model fits. *** denote *p <* 0.001 (one-sided paired t-test).

To demonstrate these two strategies, we considered a simplified scenario using single-electrode *µ*Stim with a 10×10 Utah array, where all electrodes could be experimentally tested to obtain ground-truth neural responses. Trial-averaged latent neural responses exhibited spatially smooth structure across the array, with nearby electrodes tending to induce similar neural responses (Fig. 4B). When all stimulation electrodes were used for training, even a naive multilayer perceptron (MLP), which does not use either strategy, successfully learned the stimulation-response relationship (Fig. 4C). However, when the same MLP model was trained using samples from only 50% of stimulation electrodes, representing a situation where only a subset of *µ*Stim configurations could be tested in a single subject, it failed to capture the spatially smooth structure (Fig. 4D, top left). Consequently, prediction error for untested configurations increased substantially compared to the model trained on all stimulation electrodes (Fig. 4E, first bar vs. dashed-line). This result highlights the need for models that can generalize response prediction to untested stimulation electrodes by exploiting the spatial structure in the stimulation-response relationship.

To address this need, we first demonstrate the strategy of learning transferable stimulation-response structure from other subjects. In our experimental setup, spatial smoothness of stimulation responses was consistently observed in different implanted arrays (Fig. S6). Using data from other subjects, this shared property can be pre-learned, constraining the model to produce similar neural responses for nearby stimulated electrodes. We evaluated this strategy by first training the MLP model using stimulation-response samples from another subject’s array, including all of its stimulation electrodes. Subsequently, the model was further trained using samples from the target subject’s array, using only 50% of the stimulation electrodes. This setting replicated the scenario where the number of samples available from a target subject is limited, but larger datasets from other subjects are readily available. The resulting model (“Cross-subject, non-spatial”, Fig. 4D, bottom left) achieved higher prediction accuracy for untested configurations than the model trained only on the target subject array (Fig. 4E, first bar vs. second bar, one-sided paired t-test, *p <* 0.001). Thus, although spatial structure was not explicitly embedded in the MLP model, with sufficient data it learned the relationship between different stimulated electrodes from the samples of the other subject’s array (Fig. S6), which enabled generalization to untested configurations in the target subject.

The second strategy is to incorporate prior knowledge about the stimulation-response relationship into the model architecture. A model architecture especially suitable for the structure we observed in the array is a CNN, which incorporates prior knowledge of spatial smoothness in the input space. In other words, stimulating electrodes that are closer together on the array should produce more similar neural responses. The CNN model trained on the 50% of the stimulation electrodes in the target subject (“Single subject, spatial”, Fig. 4D, top right) achieved higher prediction accuracy on untested configurations than the MLP trained on the same samples (Fig. 4E, first bar vs. third bar, one-sided paired t-test, *p <* 0.001). Thus, the spatial smoothness imparted by the CNN model enabled effective generalization to untested configurations. By combining both strategies (Fig. 4D, bottom right), using samples collected from other subjects and incorporating the prior knowledge into the model architecture, prediction performance improved further (Fig. 4E, third bar vs. fourth bar, one-sided paired t-test, *p <* 0.001). Although combining both strategies yielded the best performance in this demonstration, the benefit of each strategy depends on the experimental setting. For example, in OMiSO-san’s experiments, we did not use datasets from other subjects because we found that incorporating data from other subjects provided only marginal additional benefit. While incorporating data from other subjects can provide large benefits when the number of stimulation-response samples available from the current subject is limited, as is often the case in clinical applications, its benefit may be smaller when samples can be collected from the same subject across multiple sessions, as in animal experiments.

### Stimulation selection: Choosing one stimulation configuration to test in limited time

When selecting a stimulation configuration to induce a desired target state guided by predictions from a stimulation-response model (Fig. 5A), it is important to consider the trade-off between selection accuracy and computation time. Here, selection accuracy is quantified by the additional error to the target state resulting from selecting a suboptimal stimulation configuration, beyond the error that would result from an ideal selection based on predictions by the stimulation-response model. To illustrate this trade-off, we compared three strategies for selecting a single configuration among 15,504 possible 5-electrode *µ*Stim configurations (using data from [36]). We used this dataset because it spanned the largest stimulation parameter space evaluated in our experiments, allowing us to best demonstrate the tradeoff between accuracy and computation time.

**Fig. 5:**
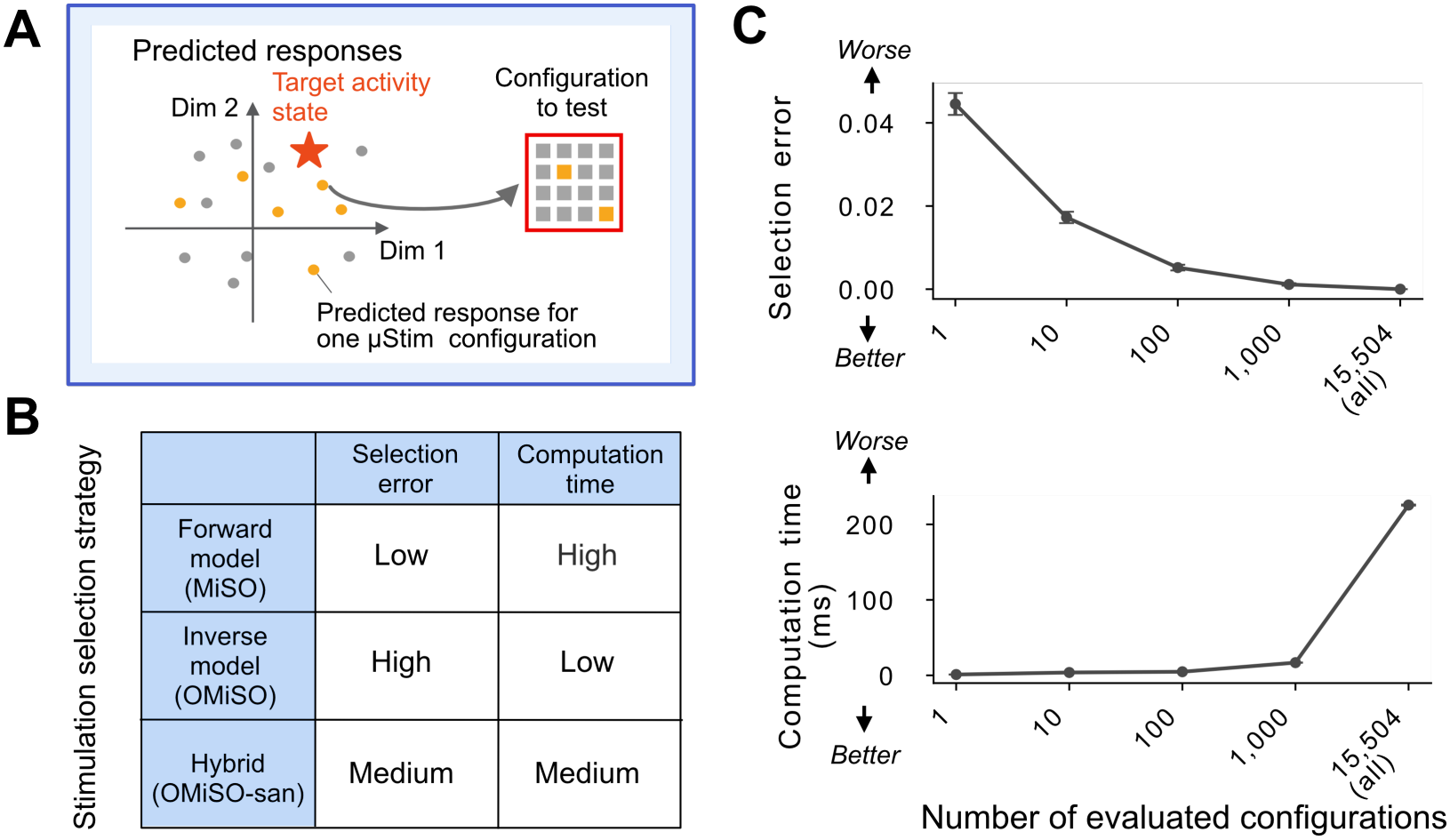
Design approaches for stimulation selection. (A) Stimulation selection: to reach the target neural state (red star), a single *µ*Stim configuration to test needs to be identified within the limited computation time available during each closed-loop stimulation trial. This is done by selectively evaluating the predicted responses of different *µ*Stim configurations (orange dots: evaluated configurations; gray dots: non-evaluated configurations, for which response predictions are unavailable at the time of stimulation selection). Note that *µ*Stim configurations are evaluated using the predicted responses by the forward model, without physically delivering stimulation to test them. (B) Summary of the tradeoff between selection error and computation time for different stimulation selection strategies. (C) Selection error and computation time, while varying the number of evaluated configurations by the hybrid strategy. The selection error (top panel) was computed as the excess L1 error to the target state incurred by the configuration selected by the hybrid strategy relative to the best configuration. The best configuration was identified using the forward model to predict responses to all stimulation configurations. The computation time (bottom panel) was computed by evaluating the required time to select a stimulation configuration (see Methods). The 15,504 *µ*Stim configurations used in this analysis consisted of all possible 5-electrode *µ*Stim configurations chosen out of 20 stimulation electrodes [36]. Error bars indicate standard error across 100 simulations using different randomly selected target states.

First, a forward model-based strategy prioritizes selection accuracy and is therefore ideal when computation time is not constrained or sufficient computation resources are available (Fig. 1C, left). Under this strategy, neural responses are predicted for all possible *µ*Stim configurations (without actually testing them with brain stimulation), which allowed us to choose the best model-predicted configuration to achieve the target state (Fig. 5B, Forward model). Predicted responses can be precomputed and stored in a lookup table, as in MiSO [33], or generated during each trial. In both cases, evaluating all stimulation configurations becomes computationally expensive as the number of configurations increases and may be difficult to accomplish under the time constraints. For example, in our OMiSO-san experiments with *µ*Stim of a pair of electrodes, the available time for stimulation selection was 50 ms per trial (see Methods), which was insufficient to evaluate all 2,016 pairs.

Second, an inverse model-based strategy prioritizes computation time and is therefore suitable for scenarios with strict time constraints or limited computation resources in each closed-loop stimulation trial. The inverse model directly maps target states to stimulation configurations expected to induce them (Fig. 1C, top right). The inverse model can be trained offline, for example using synthetic stimulation-response pairs generated by a forward model [36]. This strategy reduces computation time because selection requires only a single evaluation of the inverse model on each trial (Fig. 5B, Inverse model). However, it may introduce additional error beyond that of the forward model itself due to imperfect model inversion. This limitation can become more noticeable as the stimulation parameter space grows, since stimulation-response mappings are often many-to-one (Fig. S7). With many-to-one mappings, multiple *µ*Stim configurations can induce the same neural state, making it challenging for the inverse model to reliably converge to a configuration that produces the target state. For example, the model may converge to an intermediate configuration between multiple configurations that induce the same state, which may not itself produce the target state.

Third, a hybrid strategy balances selection accuracy and computation time by combining the forward and inverse model-based approaches (Fig. 1C, bottom right; Fig. 5B, Hybrid). Under this strategy, the predicted configuration from the inverse model is used to propose a small set of promising configurations for further evaluation. These candidate configurations are then evaluated using the forward model to select the configuration predicted to minimize the error to the target state. In this way, the inverse model reduces the number of configurations that need to be evaluated, while the forward model refines the final selection to mitigate model inversion errors. We can vary the number of candidate configurations. Evaluating all configurations (Fig. 5C, far right) is akin to the forward model-based strategy, whereas evaluating a single configuration (Fig. 5C, far left) is akin to the inverse model-based strategy. While evaluating more configurations decreases selection error (Fig. 5C, top), it comes at the cost of increased computation time (Fig. 5C, bottom). Setting the right balance for this tradeoff between computation time and selection error depends on the available computation time and resources. In OMiSO-san, we evaluated 200 configurations in each trial, which was the most we could reliably evaluate with the GPU resources available within the 50 ms computation time window (Fig. 2A).

### Prediction update: Accounting for changes in stimulation-response relationship

During closed-loop stimulation, adaptation to repeated stimulation [38], changes in the brain state over time [39, 40], or recording instabilities [41, 42] may lead to inaccurate response predictions (Fig. 6A) and require updates in the prediction from newly collected stimulation-response samples. One strategy is to update predictions only for stimulation configurations that have been tested (Fig. 6B, filled orange dots), while leaving predictions for untested configurations (Fig. 6B, unfilled orange dots) unchanged (Fig. 1D, left; Fig. 6C). For example, MiSO [33] stores predicted responses in a lookup table and updates only the entries corresponding to tested configurations. As a result, predictions for untested configurations remain unchanged throughout a closed-loop stimulation session. An alternative strategy is to update the predictive model(s) itself during closed-loop stimulation, enabling newly acquired stimulation-response samples to influence the predictions for untested configurations through the learned stimulation-response structure (Fig. 1D, right; Fig. 6D). For example, the response from testing one stimulation configuration can inform how the predicted responses for other similar but untested configurations should be updated. In OMiSO-san, updating the forward model changes response predictions for both tested and untested configurations.

**Fig. 6:**
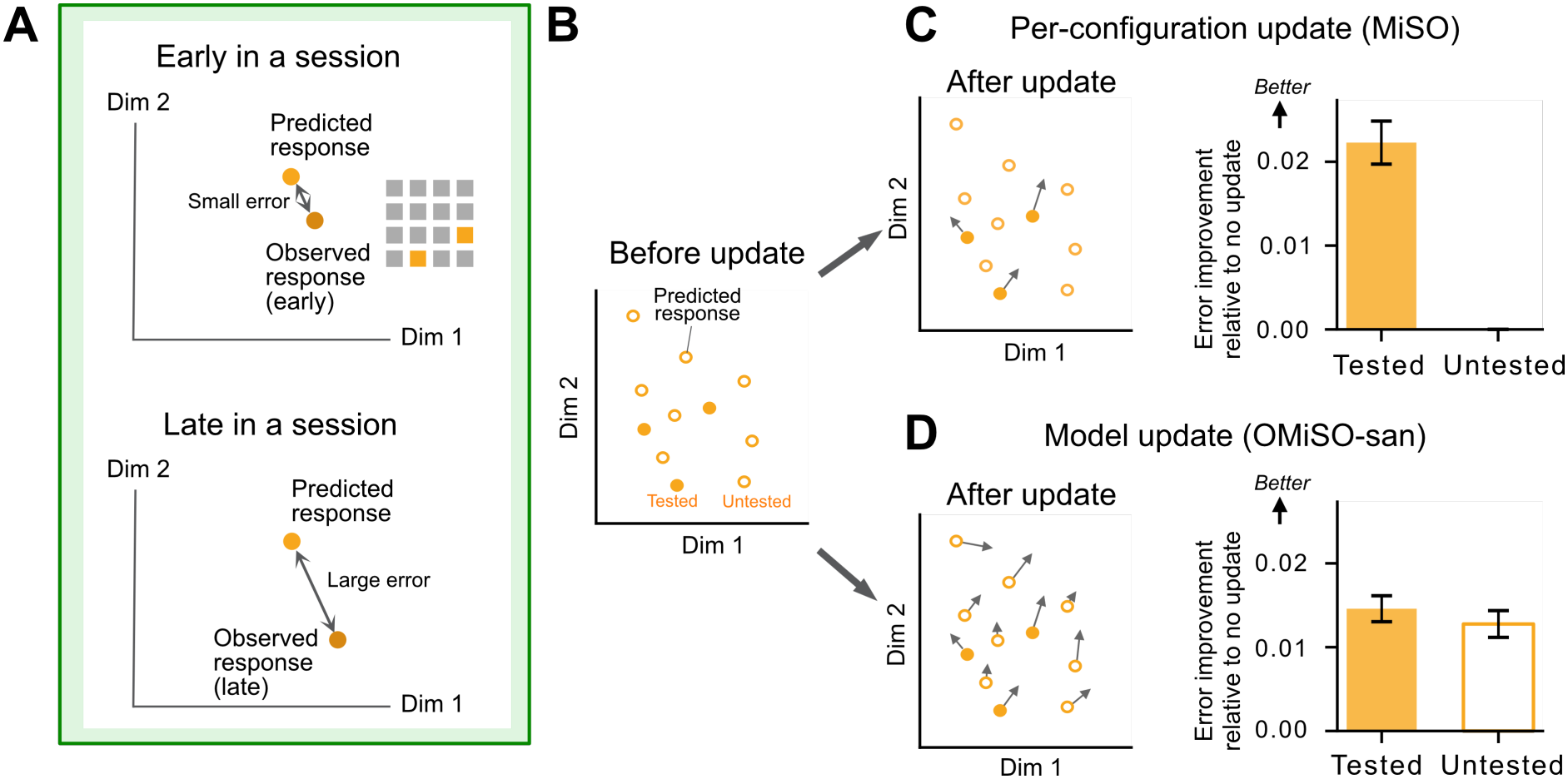
Design approaches for updating predictions. (A) If stimulation responses change over time within a session, response prediction needs to be updated to reduce prediction errors. Top: Early in a session, the predicted response (light orange dots) to stimulating two electrodes (filled orange squares) within an array grid achieves a small error to the observed response (dark orange dot) when this stimulation configuration is tested. Bottom: Later in the session, the prediction error increases because the observed response induced by the same stimulation configuration has changed over time, while the predicted response remains unchanged. (B) Predicted responses for all stimulation configurations by the model at the beginning of a closed-loop stimulation session. Filled and unfilled orange dots indicate configurations tested and untested, respectively, during a hypothetical closed-loop stimulation session. (C) Updated response predictions using the per-configuration update approach. Predictions are updated only for tested configurations (filled dots/bar). Left: Small arrows indicate prediction updates made during the closed-loop stimulation experiment. Right: Improvement in L1 error computed using real data (see Methods). Error improvement was calculated as the average reduction in L1 prediction error across 50 random electrode assignments (50% tested and 50% untested in each split), with error bars indicating the standard error of the mean. (D) Updated response predictions using the model update approach. Predictions were updated for both tested and untested configurations (unfilled dots/bar). Same visualization conventions as in (C).

To compare these two prediction update strategies, we simulated the response prediction update procedures implemented in MiSO [33] and OMiSO-san, which use a per-configuration prediction update and a model update, respectively (Fig. 1D). Specifically, we used stimulation-response samples collected during the first half of an experimental session to update predictions using either MiSO or OMiSO-san. We then evaluated the updated predictions using samples from the second half of the session and compared their accuracy with that of the original predictions (i.e., without prediction updates; see Methods). With MiSO, prediction accuracy improved only for tested configurations and not for untested configurations (Fig. 6C), limiting the extent to which newly collected samples could influence predictions. In contrast, OMiSO-san improved prediction accuracy for both tested and untested configurations (Fig. 6D), but of a cost. Because the model update used newly acquired samples to update predictions across configurations, rather than treating each tested configuration independently, updates were compromised among the tested configurations. Consequently, the per-configuration update strategy achieved greater improvement for tested configurations alone (Fig. 6C and D, compare the two filled orange bars).

## Discussion

In this work, we proposed a model-guided closed-loop brain stimulation framework for navigating vast stimulation parameter spaces to induce target neural states. The framework comprises three core components: response prediction, stimulation selection, and prediction update. Using an instantiation of this framework, OMiSO-san, we demonstrated its effectiveness to induce different target neural states using electrical microstimulation in a non-human primate. OMiSO-san used predictive models to guide stimulation selection and adaptively updated the stimulation configurations during the experiments. This enabled OMiSO-san to more accurately induce the target neural states than a closed-loop stimulation method without a predictive model.

Our model-guided closed-loop stimulation framework offers several advantages over methods that do not use a stimulation-response model [28, 29]. First, once trained, the model can guide stimulation selection from the beginning of subsequent sessions, with only a brief calibration period for the current session or subject. In contrast, methods that do not use a stimulation-response model, such as evolutionary algorithms [29], typically require substantial exploration at the beginning of each session to identify effective stimulation configurations. Second, the model can predict neural responses to untested stimulation configurations, whereas methods without a stimulation-response model only have information about tested configurations. This is particularly valuable in large stimulation parameter spaces where experimentally testing all possible configurations is impractical. The model can help identify promising configurations based on their predicted responses without directly testing them.

Our framework also differs from previous model-guided approaches in how the predictive models are constructed. Previous approaches have either trained stimulation-response models using samples collected within individual sessions [31, 34, 35] or relied on handcrafted mechanistic models that explicitly represent the underlying brain circuits [30, 32]. In contrast, our framework trains predictive models in advance using stimulation-response samples accumulated across multiple sessions and/or subjects. The resulting models can then be used during closed-loop stimulation without requiring large amounts of session-specific training data or a detailed understanding of the underlying brain circuits, which may not be available in many applications. This approach can leverage more expressive models that benefit from large training datasets, such as deep neural networks (used in OMiSO-san) and potentially transformer-based architectures [43, 44]. A similar model-based approach to our framework has recently achieved promising results in visual cortex [45]. An important direction for future work is to investigate how the model-guided stimulation framework generalizes across brain regions with different functional organizations, such as highly topographically organized visual cortex [46] and less topographically organized prefrontal cortex [47].

While we demonstrated our framework with electrical microstimulation, our framework can be extended to other stimulation modalities, including deep brain stimulation [3], transcranial magnetic, electric and focused ultrasound stimulation (TMS, tES and tFUS) [48], and holographic optogenetics [18]. Such extensions would primarily require designing the stimulation-response model to represent the structure of the stimulation parameter space for each modality. For example, tFUS may require a model architecture that captures the three-dimensional spatial distribution of stimulation, whereas other applications may require representations of stimulation frequency, amplitude, and pulse width. By customizing the model architecture to the structure of the stimulation parameter space, the same model-guided stimulation selection and model update principles can be applied across different modalities.

Our framework provides an experimental approach for investigating the causal relationship between neural activity and behavior. Brain stimulation has long been used to probe brain function by perturbing neural activity and examining its effects on behavior [4–6]. Although stimulation can influence behavior when neurons with similar properties are spatially localized [46, 49], inducing specific population states that causally affect behavior can be more challenging in brain areas with more complex functional organization [47]. In the latter case, identifying effective stimulation configurations may require exploring a large space of stimulation parameters. OMiSO-san and related methods can rapidly identify stimulation configurations likely to induce behaviorally-relevant neural population states. For example, it could be used to drive neural activity to different preparatory neural states in motor cortex to assess how these states influence subsequent behavior [50].

The following are several design considerations when adopting our framework for clinical applications. First, since fewer stimulation-response samples may be available from each patient, it will be important to leverage stimulation-response samples collected across patients and to apply models that can be trained using limited patient-specific samples [51]. Second, clinical systems will require the selection of stimulation parameters that remain within clinically acceptable safety limits set by regulatory agencies [52]. Third, for stimulation to be successful in a chronic real-world setting, the solution needs to adapt and respond to changes in neural activity over months or years [53, 54]. The framework we propose can accommodate these clinical requirements. Specifically, our framework can leverage stimulation-response samples collected across patients and use models that can be trained with limited patient-specific samples. Stimulation selection can also be constrained to ensure that the selected parameters remain within clinically acceptable safety limits. The prediction update strategy can learn and account for changes in neural activity over an extended period of time. It remains to be seen whether our framework provides improved performance (e.g., better clinical outcomes or reduced time spent adjusting stimulation parameters) compared with conventional clinical practice, in which stimulation parameters are selected empirically during in-person visits [37].

More broadly, by providing a means to induce specific neural states by searching a vast stimulation parameter space, our framework expands the experimental tools available for causal perturbation. This capability opens new opportunities to causally test how different neural states influence subsequent behavior and to develop novel neuromodulation therapies.

## Acknowledgment

This work was supported by the Raynor Cerebellum Project, Japan Student Services Organization fellowship, NIH CRCNS R01 MH118929, NSF NCS DRL 2124066, and Simons Foundation NC-GB-CULM-00003241-05. The authors are inventors on pending International Patent Application No. PCT/US25/47445, which relates to the methods developed in this paper. We are grateful to Samantha Nelson for assistance with data collection, and to our animal care staff for their dedication in caring for the animals in this study.

## Methods

### Summary of datasets

The datasets used in this study were collected from three monkeys implanted with a total of five multi-electrode Utah arrays (Blackrock Neurotech, Salt Lake City, Utah) in three different cortical areas. Monkey W had one Utah array (10 × 10 grid, 96 electrodes) implanted in area 8Ar of the PFC in each hemisphere (two arrays total). Monkey R had two Utah arrays, one implanted in the right hemisphere PFC (8 by 8 grid, 64 electrodes) and the other in M1 (10 by 10 grid, 96 electrodes). Monkey A had a Utah array (8 by 8 grid, 64 electrodes) implanted in V4. Each monkey performed either a visually-guided or a memory-guided saccade task. The table below summarizes the datasets used in each figure. The experimental protocol for the closed-loop brain stimulation experiments with Monkey R, as well as the protocol for collecting stimulation-response samples to train the models used in the closed-loop experiments, is described in the following sections (first two rows of the table). For the other datasets, the experimental protocols are described in our previous work, with the visually guided saccade task data described in [33] and the memory-guided saccade task data described in [36].

### Recording and stimulation setup

The arrays were implanted in a sterile surgical procedure under isoflurane anesthesia. We used opiate analgesics to minimize any pain or discomfort during the perioperative period. All experimental procedures were approved by the Institutional Animal Care and Use Committee (IACUC) of Carnegie Mellon University and were performed in accordance with the United States National Research Council’s Guide for the Care and Use of Laboratory Animals.

Electrophysiological recordings were performed with a Grapevine acquisition system (Ripple Neuro, Salt Lake City, Utah). Extracellular activity was recorded from the array, bandpass filtered (1-7,500 Hz), digitized at 30 kHz, and amplified by the system. In addition, the resulting signals were high-pass filtered at 250 Hz for spiking waveform detection. Waveforms that exceeded a threshold were stored for waveform classification. Thresholds were set by taking four times the root mean squared noise of the voltage measured on each electrode during a brief period of recording prior to the experiment onset. Stored waveforms were classified as either noise or spikes using an artificial neural network [55], either online during closed-loop stimulation or offline for other analyses. All spiking waveforms that survived this classification on a given electrode were grouped together and treated as multiunit activity.

Using a Grapevine system and xippmex software, we delivered electrical microstimulation (*µ*Stim) with nano2 + stim headstages. In all experiments, we used the same array for both recording of neural activity and brain stimulation. For monkeys who had multiple arrays, the neural activity recorded from the non-stimulated array(s) was not included in our analysis.

To demonstrate the advantages of a model-guided closed-loop stimulation framework, we conducted closed-loop *µ*Stim experiments with Monkey R (Fig. 3, Table 1). While Monkey R had two arrays implanted, one in the PFC and one in M1, we used the PFC array for the experiments because it had a greater number of electrodes with spiking signals than the M1 array. The *µ*Stim configurations tested in the closed-loop stimulation experiments included all possible two-electrode spatial combinations selected from 64 electrodes (2,016 configurations in total, i.e., 64 choose 2). While we stimulated five electrodes from a 10×10 array in the previous study [36], here we chose to stimulate two electrodes on the 8×8 array because stimulating a large number of electrodes simultaneously in a small spatial region could reduce the diversity of induced neural responses. *µ*Stim was applied for 40 ms as a 100 Hz biphasic pulse train, with each pulse consisting of a square wave with 250 *µ*s each in the anodic and cathodic directions. The current amplitude was set to 15 *µ*A per stimulation electrode. With this moderate current level, we could induce diverse neural responses following stimulation without triggering eye movements, which could occur at higher currents.

**Table 1:** Summary of the sessions used in this study. RPFC indicates the right hemisphere PFC while LPFC indicates the left hemisphere PFC. All electrodes were 1.0 mm long, except the M1 array in Monkey R (which was 1.5 mm), and spaced 400 *µ*m apart. For the behavioral tasks, “Memory” indicates the memory-guided saccade task and “Visual” indicates the visually-guided saccade task.

| Figure | # of sessions | Subject | Behavioral task | # of stim. elec | *µ*Stim parameters |
|---|---|---|---|---|---|
| Fig. 3A<br>Fig. S5<br>Fig. S9 | 10 sessions<br>(incl. 5 closed-loop sessions) | Monkey R, RPFC | Memory | 2 | 15 uA, 100 Hz, 40 ms |
| Fig. 3B<br>Fig. S3<br>Fig. S4 | 28 sessions<br>(incl. 19 closed-loop sessions) | Monkey R, RPFC | Memory | 2 | 15 uA, 100 Hz, 40 ms |
| Fig. 4 | 2 sessions | Monkey W, LPFC | Visual | 1 | 25 uA, 350 Hz, 150 ms |
|  | 4 sessions | Monkey W, RPFC |  |  |  |
| Fig. 5 | 6 sessions | Monkey W, LPFC | Memory | 5 | 25 uA, 50 Hz, 40 ms |
| Fig. 6 | 2 sessions | Monkey W, LPFC | Visual | 1 | 25 uA, 350 Hz, 150 ms |
| Fig. S6 | 1 session | Monkey W, LPFC | Visual | 1 | 25 uA, 350 Hz, 150 ms |
|  | 1 session | Monkey W, RPFC | Visual | 1 | 25 uA, 350 Hz, 150 ms |
|  | 1 session | Monkey R, RPFC | Memory | 1 | 15 uA, 350 Hz, 150 ms |
|  | 1 session | Monkey R, M1 | Memory | 1 | 15 uA, 350 Hz, 150 ms |
|  | 1 session | Monkey A, V4 | Memory | 1 | 25 uA, 350 Hz, 150 ms |
| Fig. S7 | 4 sessions | Monkey W, LPFC | Visual | 1 | 25 uA, 350 Hz, 150 ms |
|  | 6 sessions | Monkey R, RPFC | Visual | 2 | 15 uA, 350 Hz, 150 ms |
|  | 6 sessions | Monkey W, LPFC | Memory | 5 | 25 uA, 50 Hz, 40 ms |

### Memory-guided saccade task

During the closed-loop *µ*Stim experiments, the monkey performed a memory-guided saccade task. This task was chosen because it produces distinct neural states in the PFC depending on the location of the remembered visual stimulus, allowing us to evaluate the robustness of neural stimulation approaches to induce target neural states from different initial neural states.

In each trial, the monkey first fixated on a dot at the center of the screen. After maintaining fixation for 100 ms, a visual stimulus appeared on the screen at one of two possible locations for 100 ms. This was followed by a delay period (the memory period), after which the central fixation dot turned off (the go cue) and the monkey performed an eye movement to the remembered location to receive a liquid reward. The location of the visual stimulus was randomly selected from two peripheral targets (45° or 225°), chosen based on the mapped receptive fields of the recorded PFC neurons.

### Experimental paradigm for closed-loop stimulation experiments

The experiments consisted of two types of sessions: training sample collection sessions and closed-loop stimulation sessions (Fig. S8). Training sample collection sessions were conducted first to obtain stimulation-response samples for training predictive models, which were subsequently used during the closed-loop stimulation sessions. In both types of sessions, the monkey performed the memory-guided saccade task.

In training sample collection sessions, we sequentially applied two randomly selected *µ*Stim configurations during the memory period of each trial to maximize the number of stimulation-response samples obtained within the limited number of trials that the monkey was motivated to perform. Specifically, 350 ms after target offset (within the memory period), we applied the first *µ*Stim configuration for 40 ms. After either 960 or 1260 ms (randomly chosen on each trial with probabilities 0.8 and 0.2, respectively), the second *µ*Stim configuration was applied for 40 ms. The interval between *µ*Stim applications was chosen to allow sufficient time for the neural state to return to baseline while remaining short enough for the monkey to perform the task. After the second *µ*Stim application and an additional 360 ms delay (within the memory period), the central fixation dot turned off (go cue), and the monkey performed an eye movement to the remembered target location. While increasing the number of training stimulation-response samples generally improves response prediction accuracy, this design could reduce accuracy if responses to the same *µ*Stim configuration differ substantially between the first and second positions within a trial. Such differences might arise because stimulation-induced responses depend on the pre-*µ*Stim neural state [36], which evolves throughout the memory period. However, we found that responses to the same *µ*Stim configuration at the first and second positions were similar in our setup (data not shown). We therefore included two *µ*Stim applications per trial to increase the number of training samples and coverage of the stimulation parameter space rather than restricting ourselves to one *µ*Stim configuration per trial. Neural activity collected during training sample collection sessions was used to identify a latent space capturing how the recorded multi-units covary (see next section). The latent activity was then used to train the predictive models for closed-loop stimulation.

Closed-loop stimulation sessions, conducted after the corresponding training sample collection sessions, were divided into two phases: a latent space identification phase and a closed-loop stimulation phase (Fig. S8). During the latent space identification phase, *µ*Stim was applied twice during the memory period of each trial using the same structure as in the training sample collection sessions. Neural activity collected during this phase was used to identify a latent space and align it to the latent space identified from the training sample collection sessions (see next section). These trials were also used to initialize the two benchmark methods (“open-loop” and “closed-loop without model” methods) to which the performance of OMiSO-san was compared.

During the closed-loop stimulation phase, only one *µ*Stim configuration was applied per trial. This was delivered with the same timing as the first *µ*Stim application during the latent space identification phase. The central fixation dot was turned off either 610 or 910 ms after the *µ*Stim offset (randomly chosen on each trial, with probabilities 0.8 and 0.2, respectively), after which the monkey was required to make an eye movement to the remembered target location to receive a liquid reward.

To serve as a control, *µ*Stim was omitted on approximately 15% of trials during training sample collection sessions and during the latent space identification phase of closed-loop stimulation sessions, and omitted on approximately 25% of trials during the closed-loop stimulation phase of closed-loop stimulation sessions. We refer to trials with *µ*Stim as “*µ*Stim trials” and trials without *µ*Stim as “no-*µ*Stim trials.” The memory period in no-*µ*Stim trials was of the same duration as in *µ*Stim trials, but the *µ*Stim application was omitted in these trials.

### Latent space identification and alignment

When the stimulation parameter space is large, one can typically test only a small fraction of all possible stimulation configurations within an experimental session. This requires merging neural activity across sessions to create a large enough set of stimulation-response samples to learn the relationship between stimulation configurations and induced neural responses. To merge neural activity across multiple experimental sessions, we identified a latent space of the high-d population activity from one of the training sample collection sessions and used it as a reference latent space, to which we aligned the latent spaces identified from the other sessions.

Following on previous work evaluating model-guided closed-loop frameworks [33, 36], we used a Factor Analysis (FA) model to identify the low-d latent space. FA captures shared variability across multiunit neural activity while enabling computationally fast latent space identification and state estimation, making it suitable for closed-loop experiments. In this study, we fit the FA model using both *µ*Stim and no-*µ*Stim trials together to define a latent space that captured both natural neural activity as well as *µ*Stim-induced activity. This design enabled us to evaluate neural responses that belong to the brain’s natural activity repertoire, as well as those that are not typically observed without perturbation.

Each *µ*Stim trial used to fit the FA model included two *µ*Stim applications, as described above. We took spike counts in 50 ms bins within a 300 ms pre-*µ*Stim period and a 300 ms post-*µ*Stim period. The post-*µ*Stim period started 10 ms after *µ*Stim offset to avoid *µ*Stim artifacts. For no-*µ*Stim trials, we extracted spike counts from the same time windows during the memory period as for *µ*Stim trials. This created 24 bins per trial (12 bins per *µ*Stim application).

The no-*µ*Stim trials were also used to extract a list of *n*_*i*_ electrodes for the *i*th session, satisfying the following three criteria: mean firing rate *>*1 Hz, Fano factor *<*8, and *<*20% coincident spiking with each of the other electrodes [36]. The FA model was fitted using only the electrodes that satisfied all three criteria. The FA model is identified as:

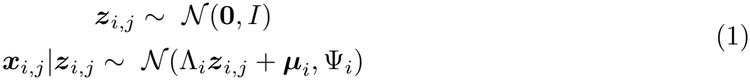

where 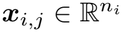 contains the binned spike counts for each electrode on the *j*th trial of the *i*th session, ***z***_*i,j*_ ∈ ℝ^*m*^ (with *m < n*_*i*_) is the corresponding latent state, 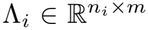 is the loading matrix whose columns define the latent space, 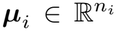 contains the mean spike counts for each electrode, and 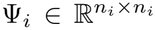 is a diagonal matrix capturing the independent variance of the spike counts for each electrode. The latent dimensionality *m* was chosen by first computing the optimal FA model dimensionality separately for each training sample collection session (based on cross-validated data likelihoods), then finding the mode of the distribution of optimal dimensionalities across sessions (6 dimensions in our case; Table 2).

**Table 2:**
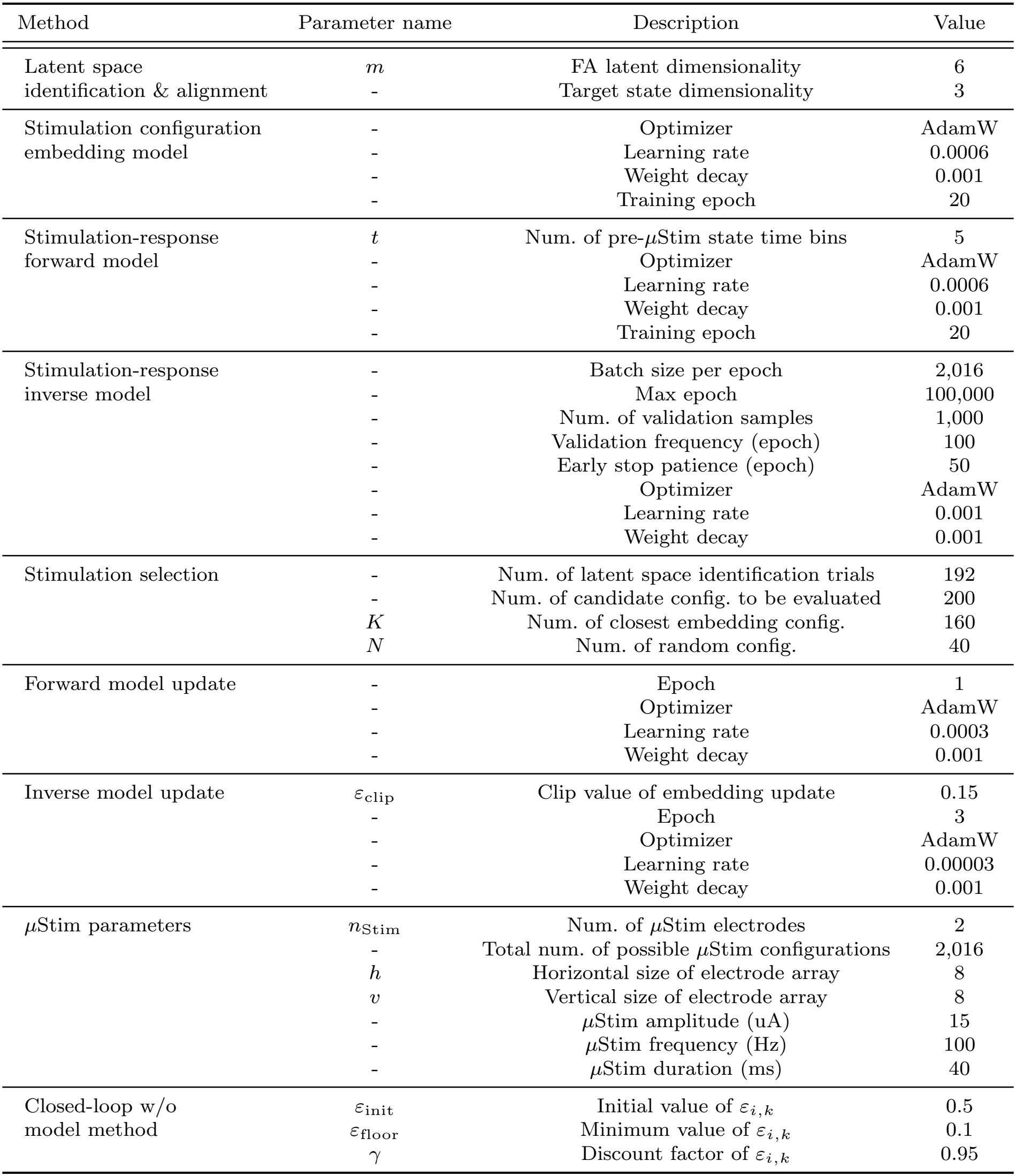
Summary of the hyperparameters.

| Method | Parameter name | Description | Value |
|---|---|---|---|
| Latent space identification & alignment | *m* | FA latent dimensionality | 6 |
|  | - | Target state dimensionality | 3 |
| Stimulation configuration embedding model | - | Optimizer | AdamW |
|  | - | Learning rate | 0.0006 |
|  | - | Weight decay | 0.001 |
|  | - | Training epoch | 20 |
| Stimulation-response forward model | *t* | Num. of pre-*μ*Stim state time bins | 5 |
|  | - | Optimizer | AdamW |
|  | - | Learning rate | 0.0006 |
|  | - | Weight decay | 0.001 |
|  | - | Training epoch | 20 |
| Stimulation-response inverse model | - | Batch size per epoch | 2,016 |
|  | - | Max epoch | 100,000 |
|  | - | Num. of validation samples | 1,000 |
|  | - | Validation frequency (epoch) | 100 |
|  | - | Early stop patience (epoch) | 50 |
|  | - | Optimizer | AdamW |
|  | - | Learning rate | 0.001 |
|  | - | Weight decay | 0.001 |
| Stimulation selection | - | Num. of latent space identification trials | 192 |
|  | - | Num. of candidate config. to be evaluated | 200 |
|  | *K* | Num. of closest embedding config. | 160 |
|  | *N* | Num. of random config. | 40 |
| Forward model update | - | Epoch | 1 |
|  | - | Optimizer | AdamW |
|  | - | Learning rate | 0.0003 |
|  | - | Weight decay | 0.001 |
| Inverse model update | *ε*<sub>clip</sub> | Clip value of embedding update | 0.15 |
|  | - | Epoch | 3 |
|  | - | Optimizer | AdamW |
|  | - | Learning rate | 0.00003 |
|  | - | Weight decay | 0.001 |
| *μ*Stim parameters | *n*<sub>Stim</sub> | Num. of *μ*Stim electrodes | 2 |
|  | - | Total num. of possible *μ*Stim configurations | 2,016 |
|  | *h* | Horizontal size of electrode array | 8 |
|  | *v* | Vertical size of electrode array | 8 |
|  | - | *μ*Stim amplitude (uA) | 15 |
|  | - | *μ*Stim frequency (Hz) | 100 |
|  | - | *μ*Stim duration (ms) | 40 |
| Closed-loop w/o model method | *ε*<sub>init</sub> | Initial value of *ε*<sub>*i,k*</sub> | 0.5 |
|  | *ε*<sub>floor</sub> | Minimum value of *ε*<sub>*i,k*</sub> | 0.1 |
|  | *γ* | Discount factor of *ε*<sub>*i,k*</sub> | 0.95 |

**Table 3:** Framework comparison.

| Framework | Response prediction | Stimulation selection | Prediction update |
|---|---|---|---|
| MiSO [33] | CNN | Forward model-based strategy | Per-configuration prediction update |
| OMiSO [36] | CNN and LSTM | Inverse model-based strategy | Model update (inverse model only) |
| OMiSO-san | CNN and LSTM | Hybrid strategy | Model update (forward and inverse models) |

To merge neural activity across experimental sessions, we used the latent space alignment method introduced in [41] (termed “FA+Procrustes”), which has been successfully applied in brain-computer interfaces and closed-loop stimulation experiments [33, 36, 41]. Here, we defined a reference latent space with orthogonalized dimensions 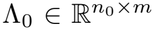 from one of the training sample collection sessions and aligned the latent space of each of the remaining training sample collection sessions Λ_*i*_ to Λ_0_. We orthogonalized the dimensions to selecte the top *m* dimensions capturing the greatest shared variance of the recorded neural activity as target dimensions. More specifically, the FA+Procrustes method solves the Procrustes problem to find an orthogonal transformation matrix *Ô*_*i*_ ∈ ℝ^*m×m*^ of the latent space from the *i*th session to maximize the alignment between Λ_*i*_ and Λ_0_. The transformation matrix *Ô*_*i*_ is applied to Λ_*i*_ to obtain the aligned latent space 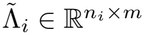:

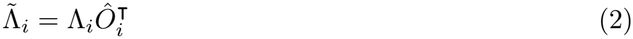

Using the aligned loading matrix 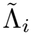, the latent neural state was estimated as the posterior mean from the FA model:

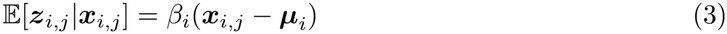

where 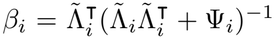. By using 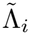, the extracted latent state E[***z***_*i,j*_|***x***_*i,j*_] resides in an aligned latent space across sessions. This makes it possible to evaluate the effect of different *µ*Stim configurations tested across many sessions within a common latent activity space.

We use the identified aligned latent space to define neural target states. Specifically, to define the neural target states, we used the top three aligned FA dimensions capturing the highest shared variance in the reference session. These three dimensions, within which we specified our targets, accounted for about 70% of the shared activity variance (Fig. S9, example FA latent space used in Fig. 3A). Although lower-variance dimensions may contain signals related to specific behaviors or brain states, activity along these dimensions was often weaker and difficult to robustly estimate. As a demonstration of model-guided closed-loop control of neural population activity, we therefore focused on the dominant shared activity among electrodes represented by the top three dimensions in the aligned FA space.

### OMiSO-san overview

OMiSO-san is a model-guided closed-loop stimulation framework designed to induce a target state by adaptively changing the locations of stimulated electrodes within an electrode array (Fig. 2B). The framework consists of three interacting components, response prediction, stimulation selection, and prediction update. Response prediction by a stimulation-response model provides knowledge about the mapping between stimulation configurations and induced neural responses. Guided by the prediction, the stimulation selection identifies a stimulation configuration to test. The newly observed stimulation-response sample is then used for prediction update, which in turn guides the next stimulation configuration selection. For response prediction, OMiSO-san trains a CNN and an LSTM-based forward model that takes the stimulated electrode locations (Fig. 2B, orange cells in the array grid) and pre-*µ*Stim neural state information as inputs and predicts the neural responses (Fig. 2B, purple box). The trained forward model is also used to train the inverse model, which outputs the predicted *µ*Stim configuration to induce the target state. For the stimulation selection, OMiSO-san employs a hybrid strategy (Fig. 2B, blue box), designed to balance computation time and selection accuracy. For prediction update, OMiSO-san updates both the forward and inverse models during closed-loop stimulation (Fig. 2B, green box). By deploying and leveraging the updated models during closed-loop stimulation, OMiSO-san adaptively changes both the response prediction and the stimulation selection.

### OMiSO-san: Response prediction

Response prediction leverages a predictive model, which learns the forward mapping between stimulation configurations and their induced neural responses. For this, we train a CNN and LSTM-based stimulation-response model that takes stimulated electrode locations and pre-*µ*Stim neural state information as inputs and the induced neural responses as outputs (Fig. S2, Stimulation-response forward model). The stimulation-response forward model *f*_*θ*_ with parameters *θ* is defined as:

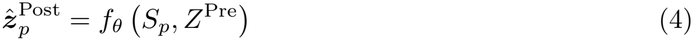

where 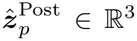 is the predicted post-*µ*Stim state in the top three aligned FA dimensions, *S*_*p*_ ∈ ℝ^8*×*8^ is the grid representation of the *p*th *µ*Stim configuration with binary entries, where ones and zeros indicate stimulated and non-stimulated electrodes respectively, and *Z*^Pre^ ∈ ℝ^3*×*5^ is the pre-*µ*Stim neural states across 5 time bins. In addition to the *µ*Stim configuration, this model also incorporates the pre-*µ*Stim neural states because including the pre-*µ*Stim states improves response prediction accuracy compared to using the *µ*Stim configuration alone [36].

To learn this forward model, OMiSO-san first trains the CNN component (Fig. S2B) independently, which does not take pre-*µ*Stim input information, to obtain a compressed representation or embedding of the *µ*Stim configurations. We term this component of the forward model the embedding model, and denote it by *ϕ*_*ψ*_ with parameters *ψ* ∈ *θ*. The embedding model transforms discrete *µ*Stim configurations into continuous embedding vectors. More specifically, given the *p*th *µ*Stim configuration grid *S*_*p*_, the embedding model generates an *e*-dimensional embedding vector

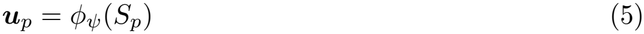

where ***u***_*p*_ ∈ ℝ^*e*^ corresponding to the configuration *S*_*p*_, and *e* is a hyperparameter (set to *e* = 8 in our implementation). Using this continuous embedding representation of the *µ*Stim configuration makes OMiSO-san generalizable to other stimulation parameters, such as different current amplitudes and frequencies. The use of embeddings also enables a hybrid stimulation selection strategy by allowing similar *µ*Stim configurations to be identified based on their distance to each other in the embedding space (see section OMiSO-san: stimulation selection). The embedding model is trained to predict the post-*µ*Stim states induced by a given *µ*Stim grid configuration *S*_*p*_ (Fig. S2B). This allows the model to learn embeddings of *µ*Stim configurations that are useful for neural response prediction. The model was trained to minimize the mean squared error between predicted and observed post-*µ*Stim state in the 50 ms bin starting 10 ms after *µ*Stim offset (termed the “post-*µ*Stim state”, Fig. 2A). Once the training was completed, the embeddings were obtained from the last layer of the network before applying the activation function (Fig. S2). We used a CNN as the embedding model (Fig. S2, Stimulation configuration embedding model) as we previously demonstrated that CNNs effectively capture the spatial structure in the stimulation-response relationship for a Utah array [33].

For training the embedding model, stimulation-response samples from the training sample collection session immediately preceding the closed-loop stimulation sessions were held out as test data, while samples from the other training sample collection sessions (3-4 sessions, 1,600-1,680 *µ*Stim trials) were randomly split into training and validation sets (80:20). This number of training sample collection sessions was chosen based on the number of stimulation-response samples required for model performance to plateau. By evaluating the model on the session immediately preceding the closed-loop stimulation sessions, we aimed to select a model that would generalize well to neural state during closed-loop stimulation sessions, as neural state recorded in temporally adjacent sessions tends to be more similar than activity recorded further apart in time. During each training run with different initialization of *ψ* and training and validation split, early stopping based on the validation loss was used to identify the best-performing model. This training procedure was repeated for 10 runs with different random initializations, and the model achieving the best performance on the held-out test set was used for subsequent forward and inverse model training as well as during closed-loop stimulation experiments.

We trained the rest of the forward model (Fig. S2A, Stimulation-response forward model other than the blue box) while freezing the weights of the embedding model component (Fig. S2A, blue box) to maintain the learned representations of the *µ*Stim configurations. This model training was performed using the same procedure and sessions used to train the embedding model. While both the embedding and forward models were trained to predict neural responses to different *µ*Stim configurations, their roles during closed-loop stimulation differ. The embedding model extracts representations of *µ*Stim configurations, which are used to choose the *µ*Stim configuration to test in each trial (see OMiSO-san: stimulation selection). Its weights remain frozen during closed-loop stimulation. In contrast, the forward model predicts pre-*µ*Stim state dependent neural responses and is adaptively updated throughout closed-loop stimulation.

### OMiSO-san: Inverse model training

Using the trained embedding and forward models, we trained an inverse model to identify a *µ*Stim configuration that can induce a target state given the pre-*µ*Stim neural state. More specifically, given a target state ***z***^Targ^ ∈ ℝ^3^ and pre-*µ*Stim states over five time bins *Z*^Pre^ ∈ ℝ^3*×*5^, the inverse model *g*_*ω*_ with parameters *ω* outputs a predicted embedding vector:

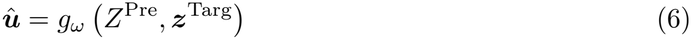

where ***û*** ∈ ℝ^*e*^ represents a *µ*Stim configuration expected to induce the target state. The inverse model *g*_*ω*_ was trained using synthetic training data similar to that in our previous work [36]. While [36] used a multilayer perceptron (MLP) that outputs the suitability of stimulating each electrode, in this study we used a MLP that outputs the embedding of a *µ*Stim configuration predicted to induce a given target state (Fig. S2C). This design choice enabled the generation of candidate *µ*Stim configurations with a hybrid stimulation selection strategy by identifying the closest embedding vectors in the embedding space (see the next section for more detail).

The inverse model maps the pre-*µ*Stim and a target state to the corresponding *µ*Stim configuration embeddings by taking *Z*^Pre^ and ***z***^Targ^ as an input and outputting ***u***. To train the model, we iterated synthetic data generation using the trained embedding and forward models, and inverse model parameter updates over multiple epochs. In each epoch, we generated 2,016 synthetic training samples by pairing each of the *P* =2,016 possible 2-electrode *µ*Stim configurations with randomly selected pre-*µ*Stim states observed during the training sample collection sessions. The trained forward model (Fig. S2A) was then used to predict the post-*µ*Stim state associated with each pairing. To train the inverse model (Fig. S2C), the post-*µ*Stim predictions were used as target states to be achieved, which together with the associated pre-*µ*Stim states, served as the inputs to the inverse model. The outputs of the model were the known *µ*Stim configurations that produced the target states (given the paired pre-*µ*Stim state), in their embedding form. These ground truth embeddings were computed using the trained embedding model. The inverse model was trained by minimizing the mean squared error between the predicted and ground truth embeddings. To avoid overfitting, we additionally generated 1,000 synthetic validation samples using the same procedure, and inverse model training was stopped when the validation error did not improve for 50 epochs. During inverse model training, the weights of the embedding and forward models were frozen.

### OMiSO-san: stimulation selection

Using the trained embedding, forward, and inverse models, OMiSO-san selects a *µ*Stim configuration to induce a target state using a hybrid strategy. This hybrid strategy offers a flexible tradeoff between selection accuracy and computation time, and can be tailored based on the available computation resources (Fig. 5). For this, OMiSO-san rapidly narrows the search to a small set of promising candidate configurations based on the *µ*Stim configuration embedding obtained from the inverse model. The forward model then refines the final selection to mitigate errors introduced by the inversion process.

At the beginning of each closed-loop stimulation session, OMiSO-san first generates embedding vectors ***u***_*p*_ for all *P* possible *µ*Stim configurations using the trained embedding model *ϕ*_*ψ*_ and stores them in memory (Eq. 5). This computation is performed before the start of closed-loop stimulation to avoid affecting the time-sensitive computations during closed-loop stimulation trials, as embedding vector generation could become computationally expensive when the total number of possible configurations *P* is extremely large.

At the beginning of each *j*th closed-loop stimulation trial, the experiment system randomly chooses a target state 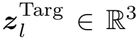 among *L* possible target states (*l* = 1, …, *L*; *L* = 4 in our experiments to test the capability to induce multiple target states within a session). Once the 5 time bins of pre-*µ*Stim states 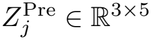 are observed, they are passed to the inverse model together with the target state 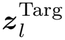 to identify a *µ*Stim configuration embedding ***û***_*j*_ expected to induce the target state using equation Eq. 6. OMiSO-san then finds *K* similar candidate configurations (*K* = 160 in our implementation) whose embedding vectors are closest to ***û***_*j*_:

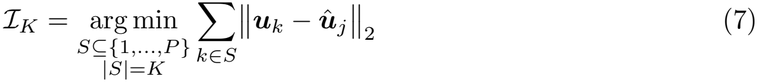

where *ℐ*_*K*_ is the set of indices of the *K* configurations whose embeddings are nearest to ***û***_*j*_. To encourage some exploration, we additionally included *N* randomly selected configurations to this candidate set (*N* = 40 in our implementation). This helps reduce the risk of OMiSO-san converging to suboptimal regions of the parameter space when the inverse model’s predictions are inaccurate. The grid representation *S*_*p*_ ∈ ℝ^8*×*8^ of the *p*th configuration among *K* + *N* candidate configurations (*p* = 1, …, *K* + *N* ) is then passed to the forward model (Eq. 4):

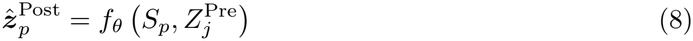

where 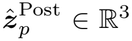 is the predicted post-*µ*Stim state. Using the predicted post-*µ*Stim states for the *K* +*N* configurations, OMiSO-san selects the *p*^*\**^th *µ*Stim configuration expected to minimize the error to the target state:

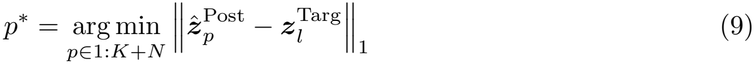

The selected *µ*Stim configuration *S*_*j*_ ∈ ℝ^8*×*8^ is then applied, and the observed neural response 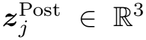 is stored to update the forward and inverse models, as described in the next section. All computations required for stimulation selection were completed within 50 ms (i.e., a twentieth of a second) in our implementation. The design of this stimulation selection procedure was inspired by a previously proposed method for reinforcement learning in large discrete action spaces [56]. In their work, discrete actions were represented in a continuous embedding space, and nearest-neighbor search was used to identify a small set of promising candidate actions with sub-linear lookup complexity (i.e., less than linear scaling with the total number of actions). OMiSO-san adopts a similar approach by representing discrete *µ*Stim configurations in a continuous embedding space and using nearest-neighbor search to identify candidate configurations for forward model evaluation. This approach enables the computation time required for stimulation selection to scale sub-linearly with the total number of possible configurations *P* (*P* = 2, 016 in our implementation), facilitating the use of OMiSO-san in even larger stimulation parameter spaces than those considered in our study.

### OMiSO-san: prediction update

To improve the response prediction and stimulation selection over time, OMiSO-san updates the forward and inverse models during closed-loop stimulation using newly observed stimulation-response samples. For this, OMiSO-san accumulates a newly observed sample from each closed-loop stimulation trial consisting of pre-stimulation neural states 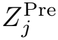, a selected *µ*Stim configuration *S*_*j*_, its embedding ***u***_*j*_ ∈ ℝ^*e*^, and the resulting post-stimulation neural response 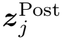. Once it collects *n* samples for each of the *L* target states, it triggers a prediction update (*n* = 5 in our experiments).

The forward model *f*_*θ*_ (Eq. 4) is updated by minimizing the mean squared error with respect to *θ* between predicted and observed post-*µ*Stim states over the accumulated samples:

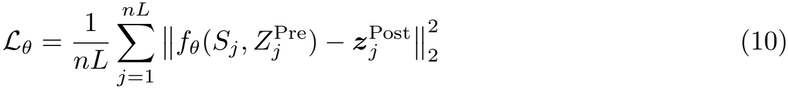

This update improves the forward model’s ability to predict post-*µ*Stim states in the current session, for both tested and untested *µ*Stim configurations, by leveraging the learned structure in the stimulation-response relationship. During prediction update the weights for the embedding model *ϕ*_*ψ*_ (Eq. 5) remained frozen to preserve a consistent representation of *µ*Stim configurations.

The inverse model *g*_*ω*_ is updated using an advantage-weighted approach similar to [36]. Briefly, *µ*Stim configurations with a positive advantage (i.e., those that achieved a small error to the target state) become more likely to be selected, while those associated with a negative advantage become less likely to be selected. More specifically, for each tested *µ*Stim configuration, we compute an advantage measuring how effective that configuration was in inducing the *l*th target state (*l* = 1, …, *L*):

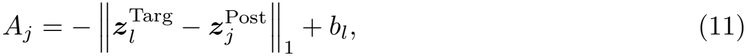

where the baseline *b*_*l*_ was defined as the average L1 error for the *l*th target across the *n* trials collected for a given update:

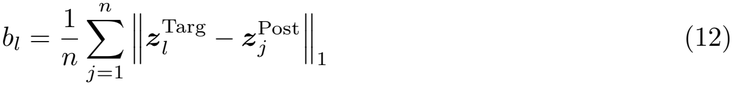

A positive advantage *A*_*j*_ means that on trial *j*, the *µ*Stim configuration induced the target state with lower error than the average error for that target, while a negative value means the error was higher than the average. We computed a target-specific baseline value *b*_*l*_ because the four target states differed in how easily they could be induced.

Using the computed advantage, the inverse model is updated over multiple epochs by performing gradient descent on the following loss function:

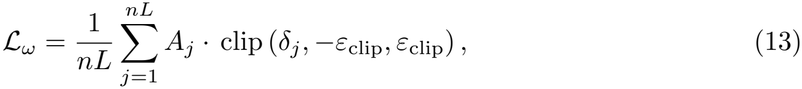

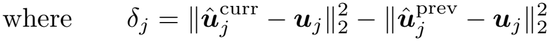

***u***_*j*_ ∈ ℝ^*e*^ is the embedding of the *µ*Stim configuration tested on trial *j* (selected after the *µ*Stim configuration embedding proposed by the inverse model 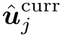 is refined with the forward model, following an hybrid strategy Eq. 9), and 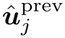 and 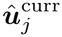 are the embeddings proposed by the inverse model (Eq. 6) generated using the current version of the model or the model previous to the last update, respectively. The term that contains 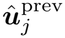 in the cost function prevents the *µ*Stim configuration proposals from varying widely between subsequent model updates. The clipping parameter *ε*_clip_ (set to be 1 in our implementation) defines the upper and lower bounds of the clip function, limiting the magnitude of the gradient update to avoid taking a too large of an update step. This clipping design was adapted from [36] to use the embeddings of the uStim configurations, instead of the suitability of stimulating each uStim electrode. To minimize Eq. 13, when a tested *µ*Stim configuration achieves a positive advantage, the model weights are updated to reduce the difference between 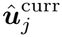 and ***u***_*j*_, increasing the likelihood that the inverse model will output similar embeddings to the tested configuration. On the other hand, when a tested *µ*Stim configuration results in a negative advantage, the model weights are updated to increase the difference between 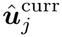 and ***u***_*j*_, reducing the likelihood that the inverse model will output embeddings similar to the tested configuration.

Once both forward and inverse models were updated using *n* samples per target, the updated models were loaded into the system for closed-loop usage. Model updates were performed independently from the closed-loop experiment computations so that they did not interfere with the time-sensitive stimulation selection process. The *n* samples per target used for the update were discarded and only newly collected samples contributed to the next model update. For both forward and inverse model updates, the number of training epochs (i.e., the number of cycles through the training dataset, here of size *n* × *L* samples) was kept small (1 epoch for the forward model and 3 epochs for the inverse model; Table 2). We chose this design to enable gradual adaptation of the models to newly collected stimulation-response samples while avoiding overfitting to the limited samples available during update.

### Target states for closed-loop experiments

In each closed-loop stimulation session, we defined *L* = 4 target states within the identified shared latent space across sessions. A small *L* limits the diversity of target states evaluated, whereas a large *L* reduces the number of trials available per target state, potentially compromising the reliability of the evaluation. We chose to use four target states per session based on the expected number of trials the animal could perform (about 800 trials per session in our experiment).

We defined the four target states to evaluate whether OMiSO-san could induce diverse neural states expected to be reachable based on the predicted latent neural responses, considering all possible *µ*Stim configurations. Specifically, to define these target states, we first used the CNN model fitted during the embedding model training (Fig. S2B) to predict 3-d latent neural responses for all possible 2,016 *µ*Stim configurations (Fig. S9, gray dots). We then applied principal component analysis (PCA) to the predicted latent neural responses to identify the two dominant dimensions of variation (Fig. S9, red and blue arrows) and defined the target states within this subspace. The target states were defined along the PCA dimensions at ±1.5 standard deviations. For example, one target state corresponded to +1.5 standard deviations along the first principal component and 0 along the second (Fig. S9, red circle). This choice provided four widely separated target states near the edges of the predicted distribution of post-*µ*Stim states, allowing us to evaluate whether OMiSO-san could identify specific *µ*Stim configurations capable of inducing diverse neural states. Because relatively few configurations were predicted to induce responses near each of these targets, identifying configurations to induce them presented a challenging test of the framework’s ability to navigate the parameter space and induce distinct neural states. To additionally evaluate the methods under different conditions, we also conducted closed-loop stimulation sessions using target states defined at ±1 standard deviation, where we were more likely to induce responses near a target with a tested configuration (Fig. S3, 14 sessions with 1.5 std target states, 5 sessions with 1 std target states).

### Baseline methods for closed-loop experiments

To evaluate the performance of OMiSO-san in inducing target states, we compared it with three benchmark methods within the same experimental sessions (Fig. 3). The four methods (OMiSO-san and three benchmark methods) were interleaved across trials, with the method used to select the stimulation configuration randomly chosen on each trial. The first method, “no-*µ*Stim,” represents neural state without any stimulation and served as a control condition.

The second method, “open-loop,” was a stimulation method without feedback based on the induced latent state (hence “open-loop”), and without any model guidance or model updates. During the latent space identification phase, this method randomly sampled electrode pairs (about 300 unique *µ*Stim configurations per session), tested them, and identified the best-performing *µ*Stim configuration for each target state. This configuration was then repeatedly applied for the remainder of the session.

The third method, “closed-loop without model,” was a closed-loop stimulation method that did not rely on a stimulation-response model. Instead, it maintained a lookup table of predicted neural responses for all possible *µ*Stim configurations, which was initialized using samples collected during the latent space identification phase, and updated it as new samples were acquired during the closed-loop experiment (as in [33]). For *µ*Stim configurations not tested during the latent space identification phase, predictions were initialized to the mean neural response across all tested configurations. A stimulation configuration was selected on each trial via an *ε* greedy algorithm that balanced exploitation and exploration. With probability 1−*ε*, the method selected the *µ*Stim configuration *p*^*\**^ ∈ 1, …, *P* that minimized the L1 error between the predicted post-*µ*Stim state and the *l*th target state:

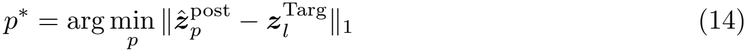

With probability *ε*, a configuration was chosen at random from all *P* possible configurations. After observing the post-*µ*Stim state 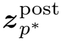 from testing the *p*^*\**^th configuration, the corresponding lookup table entry was updated as:

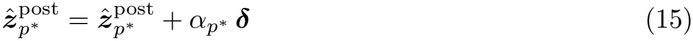

where 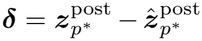 is the prediction error. The time-varying learning rate 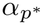 is defined as:

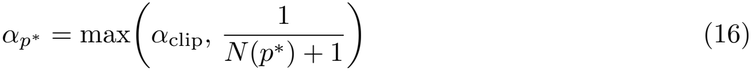

where *α*_clip_ ∈ (0, 1) (*α*_clip_ = 0.1 in our implementation), and *N* (*p*^*\**^) denotes the number of trials in the current closed-loop stimulation session that the *p*^*\**^th configuration had been tested. The +1 in the denominator prevented division by zero for configurations that had not yet been tested (if *N* (*p*^*\**^) = 0). As new stimulation-response samples were collected for the same configuration, the learning rate decreased, enabling large adaptation early in the session while progressively reducing the magnitude of subsequent updates. This lookup table update was performed even when a configuration was chosen at random from all *P* possible configurations.

### Stimulation-response model fitting with held-out *µ*Stim configurations

To demonstrate strategies for training stimulation-response prediction models, we trained multiple models using the stimulation-response samples collected with single-electrode *µ*Stim, where all possible *µ*Stim configurations (96 single electrodes on one of the Utah arrays) could be experimentally tested (Fig. 4). The data used for this analysis were collected from a monkey (Monkey W) with single-electrode *µ*Stim, rather than the monkey R used for the OMiSO-san closed-loop experiments with two-electrode *µ*Stim. Monkey W had a 96-electrode Utah array (10 by 10 grid) implanted in the right hemisphere PFC (Table 1). The datasets were collected using the same experimental protocol as in [33]. Using a single training session where we recorded responses to all 96 electrodes (3–4 repetitions per electrode), we randomly selected 50% of the *µ*Stim electrodes as tested electrodes and held out the remaining 50% of the *µ*Stim electrodes (Fig. 4A, array grid). This setup mimics a common scenario in which only a subset of stimulation configurations can be experimentally tested.

We compared two stimulation-response prediction models, an MLP (“Non-spatial”, Fig. 4D) and a CNN (“Spatial”, Fig. 4D). The MLP used a one-hot vector (96 × 1) representing each *µ*Stim configuration as input, with a value of 1 for the stimulated electrode and 0 for all other electrodes. Because this representation does not explicitly encode the spatial relationships among electrodes, the MLP does not capture spatial structure in the stimulation-response relationship. The MLP consisted of three fully connected layers with 512, 64, and 32 hidden units, respectively. Each layer was followed by a ReLU activation and dropout (probability = 0.3). The CNN architecture was adapted from the model in [33], which was used to predict responses to single-electrode *µ*Stim. The CNN received a grid-formatted input representing the spatial layout of the electrode array, with binary entries of 1 indicating the stimulated electrode and 0 indicating all other electrodes. This representation preserves the spatial relationships among electrodes, allowing the CNN to capture spatial structure in the stimulation-response relationship through convolutional filters. The MLP architecture was chosen to have a similar number of trainable parameters as the CNN (MLP: 87k; CNN: 93k).

To train both models, we used an 80:20 training-validation split of trials in the training session. Early stopping based on the validation loss was used to select the final model. Models were evaluated on test data collected during a different recording session on a subsequent day to evaluate generalization to untested *µ*Stim electrodes (Fig. 4E). This test data included responses to all 96 single electrode *µ*Stim configurations. We repeated this training and testing procedure 50 times with a different training-validation split and initialization of the model parameters. The prediction accuracy was quantified using the mean L1 error between the observed *µ*Stim-induced states and the predicted states across the 50 cross-validation splits and model initializations (Fig. 4E).

To demonstrate the strategy of leveraging samples collected from other subjects, we also used single-electrode *µ*Stim samples collected across four sessions from a Utah array implanted in the left hemisphere PFC of Monkey W (Table 1). Although these datasets were collected from the same monkey as in sessions above, they were obtained from a different implanted array recording a distinct neural population in the opposite hemisphere during different sessions. Thus, they exhibited a different stimulation-response relationship from the array implanted in the right hemisphere PFC and present the same challenge of transferring knowledge in the stimulation-response relationship as datasets collected from other subjects. Using these four sessions of data recorded in the left PFC, we first trained the same CNN and MLP models. The trained model was then fine-tuned using the right PFC dataset containing only 50% of the *µ*Stim configurations. During fine-tuning, all model parameters were updated. The prediction accuracy was evaluated using the same test session described above, which was recorded with the Utah array in the right hemisphere. As a benchmark, we also trained an MLP using stimulation-response samples from all 96 stimulation configurations (Fig. 4C). This model represented the idealized scenario in which responses to every configuration can be experimentally tested during the training sample collection sessions.

### Tradeoff between accuracy and computation time in stimulation selection

To evaluate the tradeoff between stimulation selection accuracy and computation time (Fig. 5), we performed simulations using the stimulation-response samples collected with five-electrode *µ*Stim (Table 1). These stimulation-response samples were collected from Monkey W, which was implanted with a 10×10 Utah array in the left PFC, using a memory-guided saccade task with two visual stimulus locations. See [36] for additional experimental details. We used these datasets because they contain the largest stimulation parameter space evaluated in our experiments to date, consisting of 15,504 possible *µ*Stim configurations. This large number of possible configurations allows us to demonstrate how the accuracy and computation time change as the number of evaluated configurations increases.

We compared the selection accuracy and computation time of the hybrid strategy by changing the number of evaluated configurations *K* with 1 ≤ *K* ≤ 15, 504 (Fig. 5C). The hybrid strategy involved (1) running an inverse model to infer a candidate *µ*Stim configuration given a target state and then (2) using a forward model to identify the *K* closest candidate configurations within the model’s embedding space (see OMiSO-san: Response prediction) and evaluating the *K* candidates by running the model forward to output post-*µ*Stim state predictions. We first trained a stimulation-response model that predicted post-*µ*Stim states for all possible *µ*Stim configurations. We used the same architecture as for the stimulation configuration embedding model in OMiSO-san (Fig. S2B). The model was trained using the same training and validation trial split procedure as for the embedding model (see OMiSO-san: Response prediction).

Using the trained model, we generated synthetic stimulation-response pairs for all possible *µ*Stim configurations and trained an inverse model following the same procedure described for OMiSO-san. The inverse model used the same MLP architecture as OMiSO-san (Fig. S2C), except that it received only the target state as input (omitting the pre-*µ*Stim state input) and outputted an embedding corresponding to the *µ*Stim configuration expected to induce that state. The target state was randomly sampled from the post-*µ*Stim states predicted by the trained stimulation-response model. Thus, every target state corresponded to the predicted post-*µ*Stim state of an existing *µ*Stim configuration. Therefore, it was possible to achieve a zero stimulation selection error if that configuration could be identified.

To compute the selection error, we used the trained stimulation-response model to select the *µ*Stim configuration from the *K* evaluated configurations whose predicted post-*µ*Stim state was closest to the target. The selection error was quantified as the L1 difference between the target state and the predicted state. The computation time was defined as the total time required to i) run the inverse model to infer a promising *µ*Stim configuration, ii) identify the *K* nearest candidate configurations of the promising configuration in embedding space, and iii) run the forward model to evaluate the *K* candidate configurations and select the one whose predicted post-*µ*Stim state was closest to the target. Forward model evaluation used a batch size of 256 configurations to avoid GPU memory overflow. This procedure was repeated 100 times with randomly selected target states, and error bars in Fig. 5C indicate the standard error across repetitions. Simulations were performed on an Nvidia GeForce GTX Titan X (Pascal) GPU with 12 GB of GPU memory.

### Response prediction performance for prediction update methods

Using the same training and test datasets as in Fig. 4, we compared the prediction improvement achieved by two different prediction update strategies (Fig. 6). The first strategy, the lookup table–based update used in MiSO [33], represents a per-configuration update approach (Fig. 1D, left). The second strategy, the forward model update used in OMiSO-san, represents a model update approach (Fig. 1D, right).

As in the previous section, we trained a stimulation-response model which did not incorporate pre-*µ*Stim information, and which had the same architecture as the embedding model in OMiSO-san (Fig. S2B). For the per-configuration update approach used in MiSO, we used the trained stimulation-response model to construct a lookup table containing predicted post-*µ*Stim states for all 96 single-electrode *µ*Stim configurations.

The test dataset was then used to evaluate prediction updates. We divided the trials in the test dataset into two sequential halves, using the first half for prediction updates and the second half for evaluating updated prediction accuracy. In addition, to evaluate whether updates improved predictions for configurations that were and were not tested during the update, we randomly designated 50% of the *µ*Stim configurations as tested configurations and the remaining 50% as untested configurations. Using the first half of the test trials, the lookup table was updated using the same equation as the “Closed-loop without model” method used in the closed-loop brain stimulation experiments (Fig. 3; Eq. 15), which adjusts each prediction based on the difference between the current predicted state and the observed state. For the model update approach used in OMiSO-san, we updated the stimulation-response model using the MSE between the predicted and observed states (Eq. 10). Only trials involving tested configurations were used for prediction updates, whereas trials involving untested configurations were excluded.

Using the second half of the test trials (203 trials from one session), we evaluated whether updates improved predictions for configurations that were and were not tested during the first half of the trials. For both methods, we quantified the improvement in L1 prediction error relative to the original forward model before any updates were performed. Prediction improvements were evaluated separately for tested and untested configurations. We repeated the prediction update simulation for 50 times using different random splits of tested and untested configurations.

### Summary of hyperparameters

The table below (Table 2) summarizes the hyperparameter values used in closed-loop stimulation experiments. For latent space identification, the latent dimensionality *m* for the FA model was chosen by first computing, separately for each session, the dimensionality that maximized the cross-validated data likelihood, then finding the mode of the distribution of identified dimensionalities across sessions. For the prediction model training and update, hyperparameter values, such as the learning rate, weight decay, and the number of training epochs (i.e., number of complete passes through the entire training dataset), were chosen based on previous studies [33, 36]. The hyperparameter values for stimulation selection, such as the number of candidate configurations to be evaluated by the forward model, were chosen by finding the values that could be consistently evaluated within the required time window using the GPU resources available in our experimental setup. *µ*Stim parameters (amplitude, frequency, and duration) were set to values that did not induce overt behavioral changes.

### Comparison between MiSO, OMiSO, and OMiSO-san

Our previous work introduced two model-guided closed-loop brain stimulation frameworks, MiSO [33] and OMiSO [36], upon which OMiSO-san is built. The table below summarizes the design choices made for each of the frameworks. The comparison between MiSO and OMiSO-san is shown in Fig. 5 and Fig. 6, while the comparison between OMiSO and OMiSO-san is shown in Fig. 5.

## Supplementary information

**Fig. S1:**
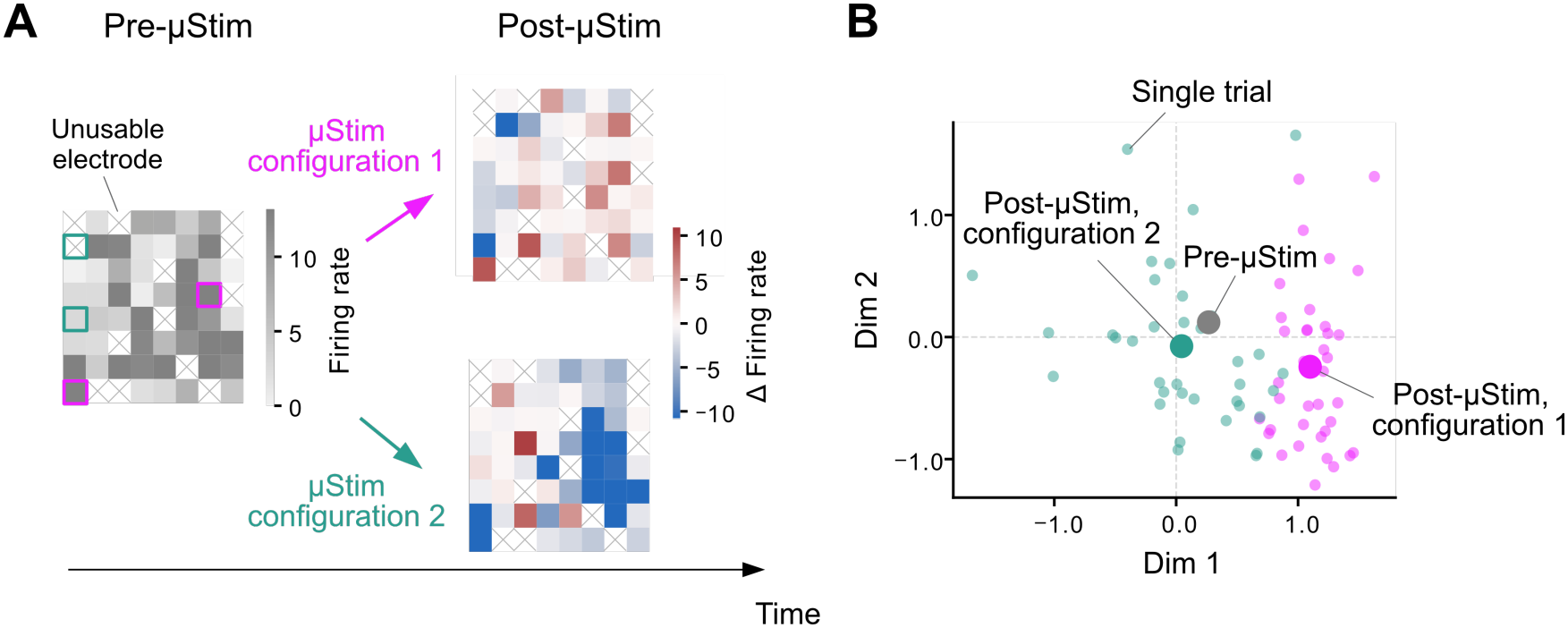
Induced neural activity: firing rates and low-d latent neural states in FA space. (A) Different *µ*Stim configurations induce different firing rate patterns across the recorded neural population (grids: multi-electrode arrays). For two example *µ*Stim configurations, with boxed cells indicating the stimulated electrodes (left panel; purple: *µ*Stim configuration 1, green: *µ*Stim configuration 2), the trial-averaged firing rates during the pre-*µ*Stim period (left, grey colorscale) and the firing rate changes induced by *µ*Stim (right, blue-red colorscale) are shown for each recorded electrode. Crossed cells indicate electrodes that did not satisfy the inclusion criteria for analysis (see Methods). (B) These differences in firing rates across individual electrodes are also reflected in the population-level neural activity. To characterize these population-level changes, we represent neural activity in a low-dimensional latent space identified using FA. Different *µ*Stim configurations induce distinct neural states within this space. Each small dot represents the neural state from a single trial, and each large dot represents the trial average.

**Fig. S2:**
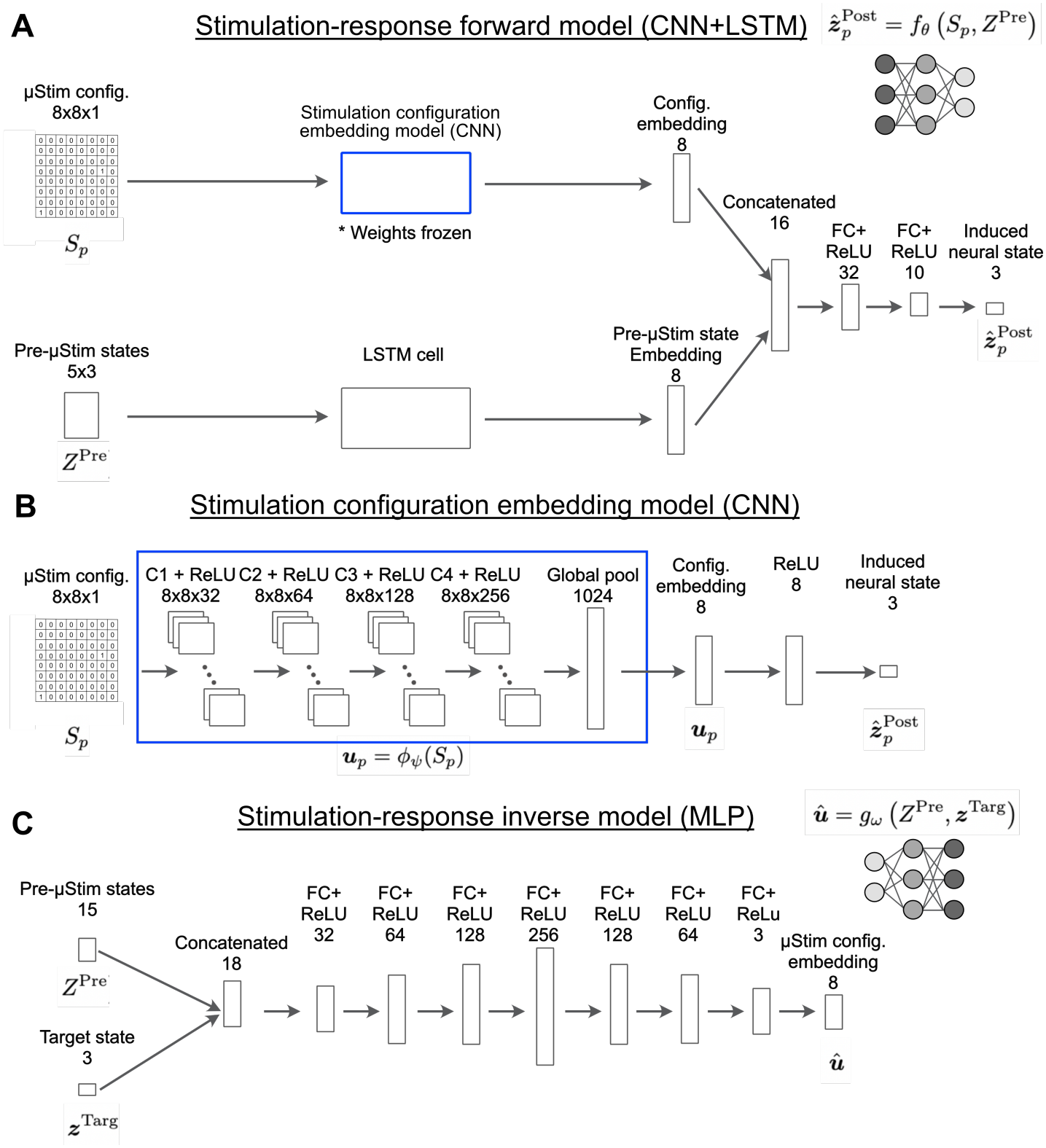
Model architectures used in OMiSO-san. OMiSO-san uses three different models to perform closed-loop stimulation. (A) Stimulation-response forward model architecture. The *µ*Stim configuration input, represented as an 8 × 8 grid with ones indicating stimulated electrodes and zeros elsewhere, is input to the CNN (upper branch). We term this CNN component of the model the “Stimulation configuration embedding model” (blue box). The detail of the CNN architecture to obtain the configuration embedding is described in panel B. During the forward model training, the weights of this component were frozen. The pre-*µ*Stim state input over five time bins is input to the LSTM (lower branch), which produces an embedding of the pre-*µ*Stim state. The resulting *µ*Stim configuration embedding and pre-*µ*Stim state embedding are concatenated and processed by two fully connected layers with 32 and 10 hidden units, respectively, to predict a 3-d latent neural state induced by the *µ*Stim configuration input. FC denotes a fully connected layer, with ReLU activations applied throughout. (B) Stimulation configuration embedding model architecture. Before training the entire forward model described in panel A, the embedding model (blue box, CNN component) was trained to transform discrete *µ*Stim configurations into continuous embedding vectors. During this stage, the pre-*µ*Stim state was not included so that the embeddings captured the characteristics of each *µ*Stim configuration, independent of the pre-*µ*Stim state. The model’s weights were learned by predicting the 3-d latent neural state induced by each *µ*Stim configuration, to learn embeddings that were useful for response prediction. C1-C4 denote convolutional layers, with ReLU activations applied throughout. (C) Stimulation-response inverse model architecture. The inverse model uses the flattened pre-*µ*Stim states and target state as inputs and processes them using multiple fully connected layers to output an 8-d embedding vector representing a *µ*Stim configuration predicted to induce the target state given the pre-*µ*Stim states.

**Fig. S3:**
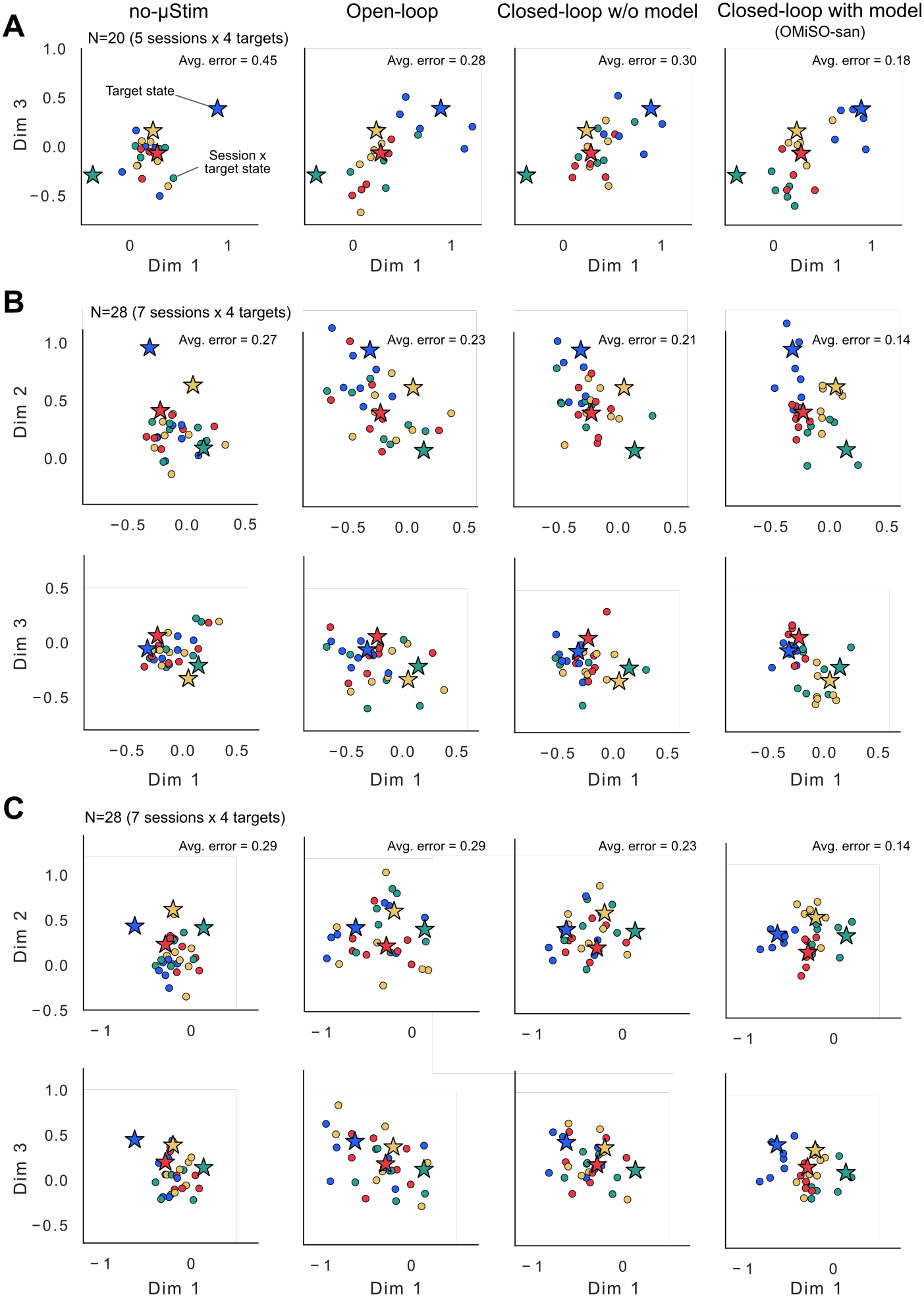
OMiSO-san induces diverse target states more accurately than the benchmark methods. To validate OMiSO-san’s ability to induce diverse target states, we ran closed-loop stimulation experiments over 19 sessions using three different sets of target states. Panels A, B, and C each represents a different set of target states indicated by the locations of the stars. Notice that the stars are located at different locations in panels A, B, and C. Each target set is defined in the 3-d FA latent space. Here, we show targets in the 2-d planes spanned by FA Dims 1-2 and 1-3 (rows). Same conventions as in Fig. 3A. Across all three sets of target states, OMiSO-san induced neural states closer to each of the target states than the three alternative benchmark methods (columns). (A) Same as Fig. 3A, but here the target states and trial-averaged induced neural states in FA dims 1 and 3 are shown. (B-C) For two other sets of target states, trial-averaged induced neural states in FA dims 1 and 2 (top row) and in FA dims 1 and 3 (bottom row). To evaluate each method’s performance, the distance between trial-averaged induced neural states (dot) and the corresponding target state (star) is computed in the 3-d latent space. These errors are subsequently averaged across all session-target pairs, as indicated in the upper-right corner of each top-row panel.

**Fig. S4:**
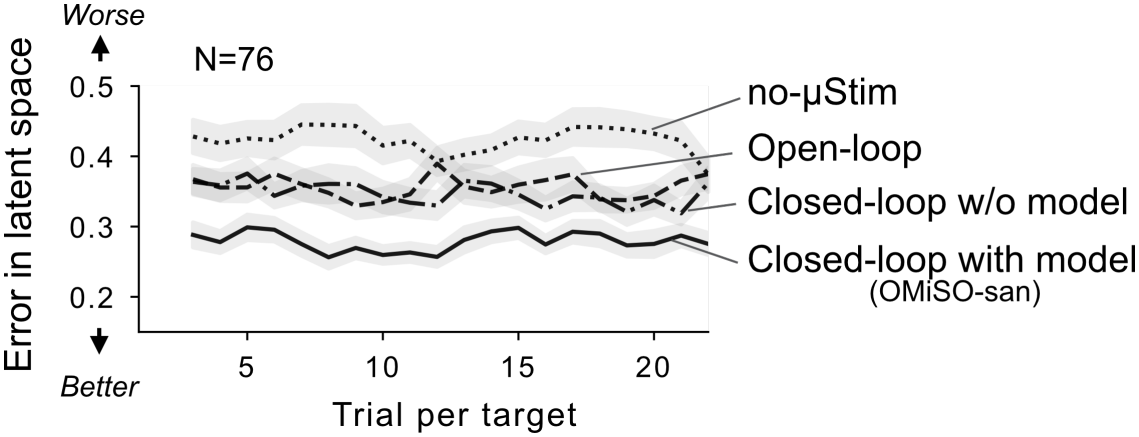
OMiSO-san outperformed the benchmark methods throughout the experimental sessions. In Fig. 3, we showed that OMiSO-san achieved smaller errors to the target states than the benchmark methods. Here, we show that smaller errors were consistently achieved by OMiSO-san throughout the entire session. The errors were computed in the 3-d FA latent space using a three-trial average of the induced response. Each line represents the average error for all session-target pairs of a given method as indicated (filled vs. dashed and dotted lines). Error bars indicate ±1 standard error across all session-target pairs (N = 76; 19 sessions × 4 target states). OMiSO-san achieved superior performance to the benchmark methods even at the very beginning of the session, where OMiSO-san had not yet leveraged any in-session samples to update the models, demonstrating the benefit of using models trained with samples from previous sessions.

**Fig. S5:**
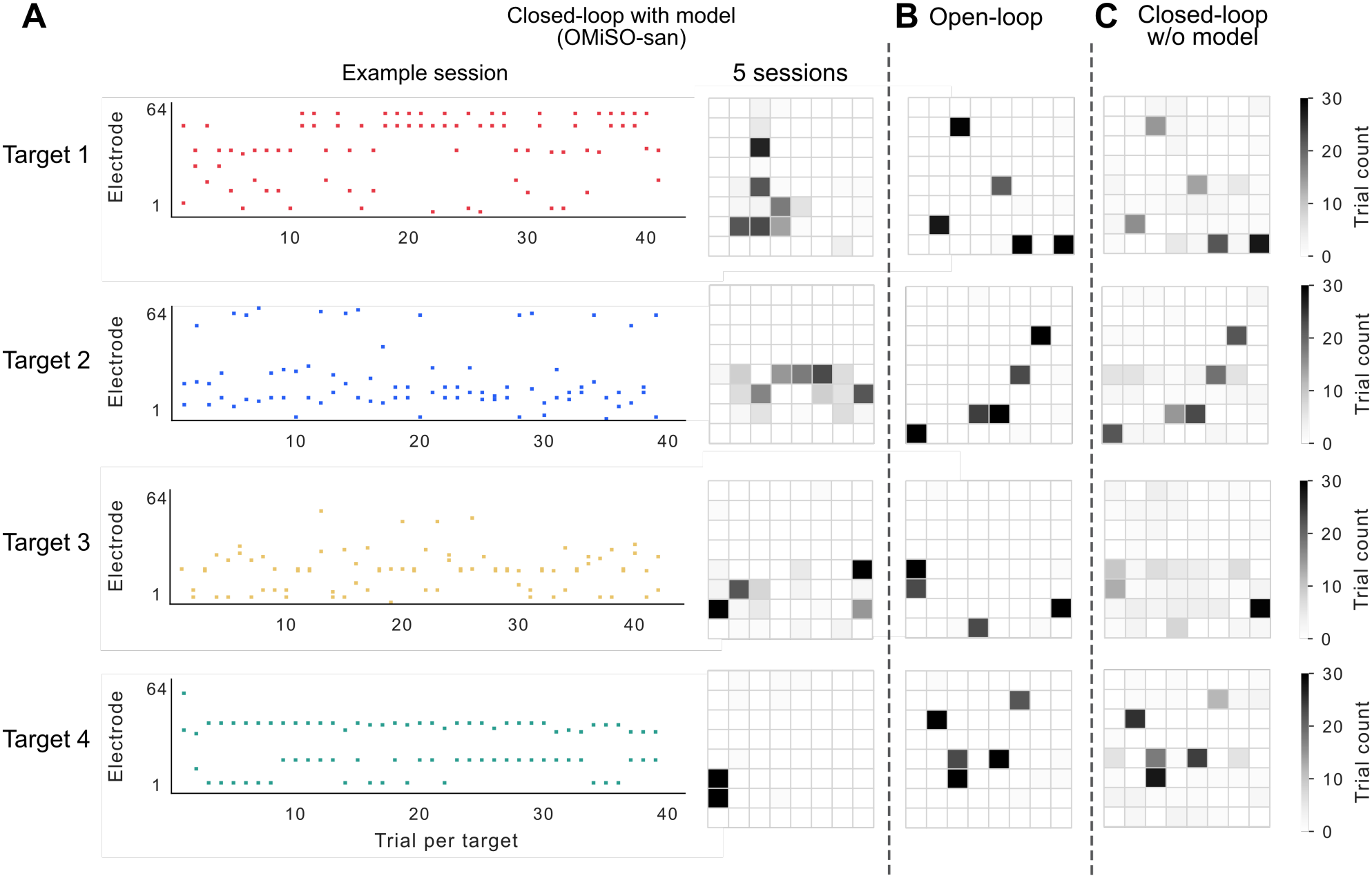
OMiSO-san selected different *µ*Stim configurations compared to benchmark methods, leading to improved performance. To understand how OMiSO-san achieved smaller errors in inducing the target states than the benchmark methods, we analyzed the *µ*Stim configurations selected by each method during closed-loop stimulation. (A) *µ*Stim electrodes selected by OMiSO-san (two electrodes per trial). Each row corresponds to one target state shown in Fig. 3A. Left (example session): dots indicate the *µ*Stim electrodes selected by OMiSO-san for each trial. The selected electrodes evolved over trials, since the forward and inverse models were updated during closed-loop stimulation. Right (five sessions): Cumulative number of times each electrode was selected to reach a given target across five sessions. OMiSO-san selected different electrodes for different target states. The electrodes selected by OMiSO-san differed from those selected by the benchmark methods (B) Open-loop and (C) Closed-loop w/o a model. This suggests that the superior performance of OMiSO-san was achieved by identifying *µ*Stim configurations that more accurately induced the target states.

**Fig. S6:**
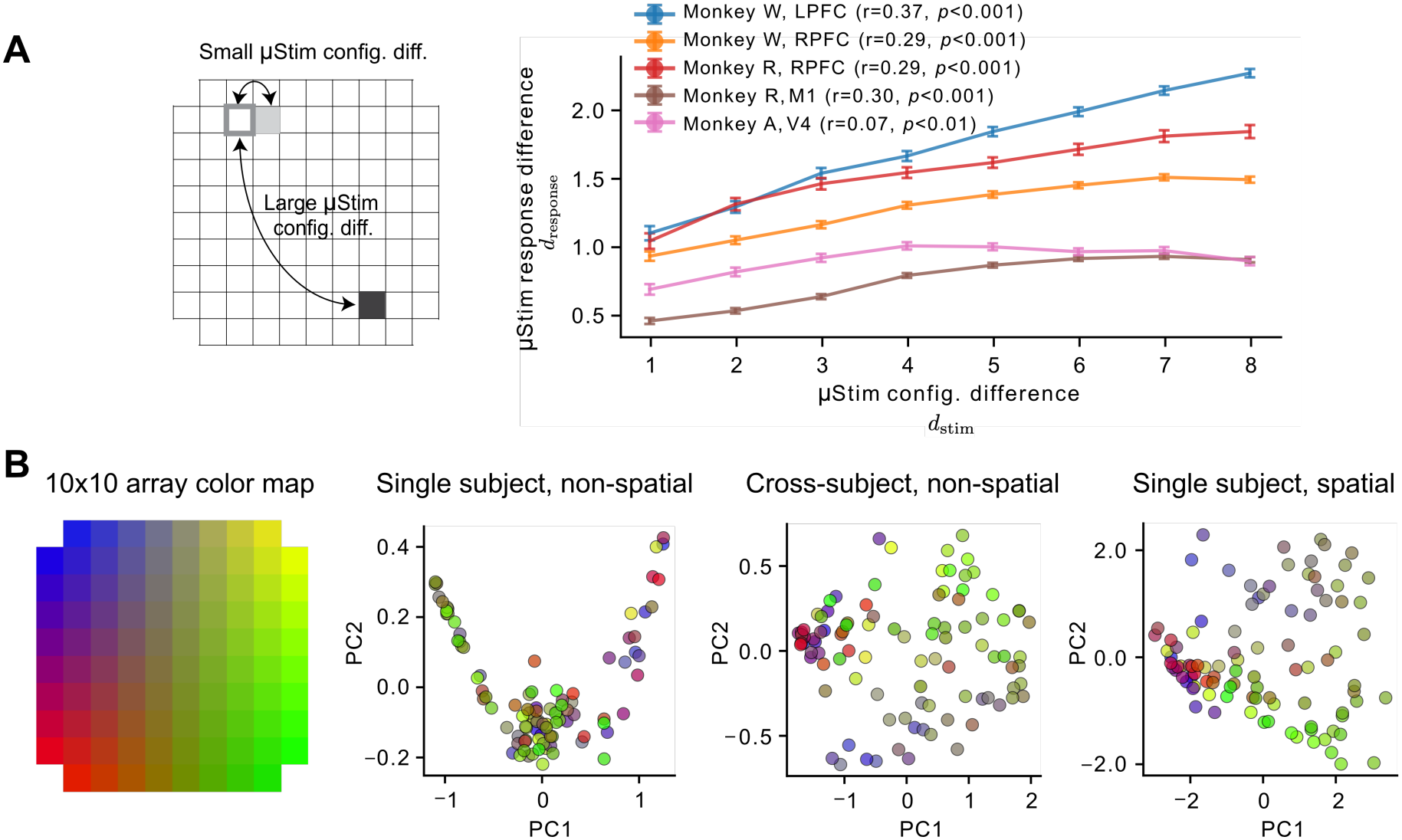
Cross-subject training enables models to learn shared spatial structure in the stimulation-response relationship. In Fig. 4, we showed that training with stimulation-response samples from other subjects improved the prediction accuracy for untested single-electrode *µ*Stim configurations. Here, we investigate how this improvement was possible. (A) Spatial smoothness across the electrode array was consistently observed across subjects. We assessed this by quantifying the relationship between the spatial distance of single-electrode *µ*Stim configuration pairs, *d*_stim_, and the distance between their corresponding latent neural responses, *d*_response_. Spatial distance was quantified using the L1 distance between electrode coordinates on the 2-D array (Left), and neural response distance was quantified using the L1 distance between response vectors within the target latent dimension(s) in the FA latent space. A positive correlation indicates that spatially nearby *µ*Stim configurations produce more similar neural responses than far away configurations (Right). Correlation coefficients and corresponding p-values are shown in the figure legend. Each line represents one electrode array. Error bars represent the standard error across all pairs within a given spatial distance (x-axis). This shared spatial structure across arrays provided an opportunity for models to learn spatial smoothness from datasets of other subjects. (B) Training the stimulation-response forward model on cross-subject datasets led the model to learn internal representations that reflected the shared spatial structure. The left panel shows the electrode array, with each electrode colored according to its physical location on the Utah array using a spatially smooth color map. To investigate the mechanism underlying the improved prediction accuracy achieved by training the stimulation-response forward model on cross-subject datasets (Fig. 4), we analyzed the internal representations learned by different models. We extracted the outputs from the last fully connected layer immediately preceding the output layer (8-dimensional for all models) for all possible single-electrode *µ*Stim configurations, applied principal component analysis (PCA), and visualized the representations using the first two principal components. When the non-spatial model (MLP) was trained only on the target-subject samples containing 50% of electrodes, its internal representations showed little spatial organization, with embeddings from nearby electrodes not clustering together (Fig. 4, Single subject, non-spatial). In contrast, training on cross-subject samples allowed the model to learn shared spatial structure across subjects, as illustrated in (A), producing spatially organized representations in which nearby electrodes were mapped to similar embeddings, despite spatial smoothness not being explicitly encoded in the model architecture (Fig. 4, Cross-subject, non-spatial). A similar spatial organization was also observed in the spatial model (CNN), where spatial smoothness is incorporated through the model architecture (Fig. 4, Single subject, spatial), as well as in the spatial model incorporating the cross subject datasets (data not included; Fig. 4, Cross subject, spatial).

**Fig. S7:**
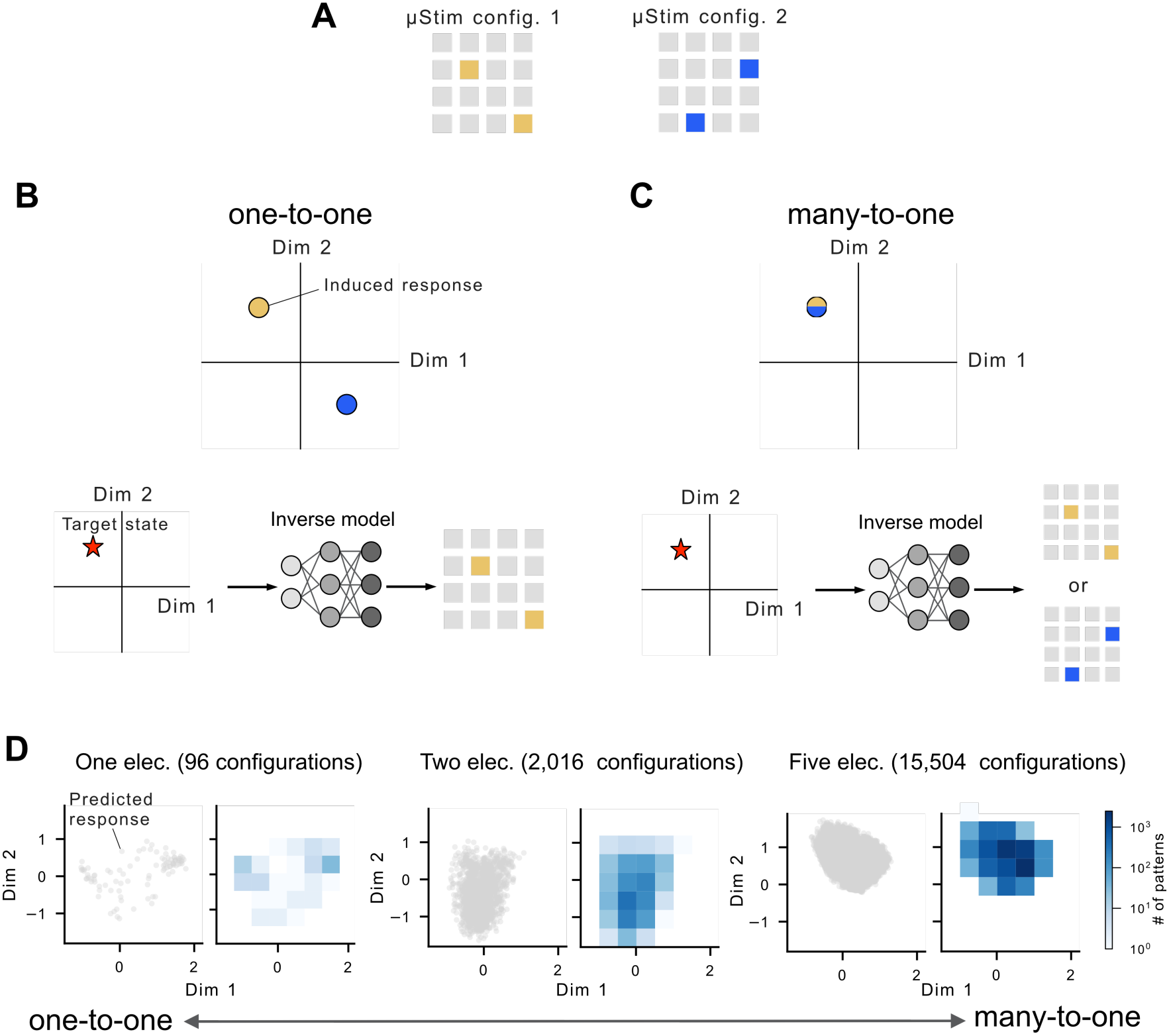
Inverse model learning becomes increasingly difficult as the stimulation-response relationship becomes a many-to-one mapping. Perfect inversion of a stimulation-response forward model is possible when each stimulation configuration induces a distinct neural response. (A) We illustrate this concept using two example *µ*Stim configurations. (B) In a one-to-one mapping, each configuration induces a distinct neural response (top), allowing the inverse model to uniquely identify the corresponding *µ*Stim configuration for a desired target state (bottom). (C) In contrast, in a many-to-one mapping, multiple *µ*Stim configurations induce the same neural response (top). In this case, the inverse model cannot uniquely determine which configuration should be selected, making accurate inversion fundamentally difficult (bottom). (D) The identifiability challenge of inversion can be exacerbated as the stimulation parameter space grows, since there are more opportunities to encounter parameter overlaps in the induced responses. To illustrate this, we analyzed the predicted neural responses for three datasets comprising single-electrode *µ*Stim using all 96 electrodes (4 sessions), two-electrode *µ*Stim using 64 electrodes (2,016 configurations; 6 sessions), and five-electrode *µ*Stim using 20 electrodes (15,504 configurations; 6 sessions). For each dataset, we trained a CNN with the same architecture as the stimulation configuration embedding model (Fig. S2B), using a binary electrode array as input (1 for stimulated electrodes and 0 otherwise) but predicting two-dimensional post-*µ*Stim FA latent states instead of three-dimensional post-*µ*Stim latent states for ease of visualization. Models were trained using an 80:20 training-validation split, and the model with the lowest validation loss during each model fit was selected for evaluation on the held-out test session. We performed 10 fits with randomly initialized weights and selected the model with the lowest test error for each dataset. The left panels show the predicted neural responses for all possible *µ*Stim configurations (gray dots), while the right panels show the number of configurations whose predicted responses fall within each region of the two-dimensional latent space. Predicted responses were binned on a two-dimensional grid in orthogonalized FA latent space (bin size: 0.5 a.u. × 0.5 a.u.), and the number of configurations within each bin was counted. Darker blue regions indicate that more *µ*Stim configurations are predicted to induce similar neural responses, reflecting a many-to-one mapping and greater difficulty in learning an accurate inverse mapping. Note that each panel in (D) is visualized in a different FA latent space, learned separately from each of the datasets. Therefore, the absolute positions, size, and shape of the clusters are not directly comparable across panels. Also, while increasing the number of stimulated electrodes may in principle increase the diversity of neural responses, this effect may not be fully reflected in these two-dimensional projections, which are used here to illustrate the inverse mapping challenge. Higher-dimensional structure may exhibit additional separability not visible in the two-dimensional visualization.

**Fig. S8:**
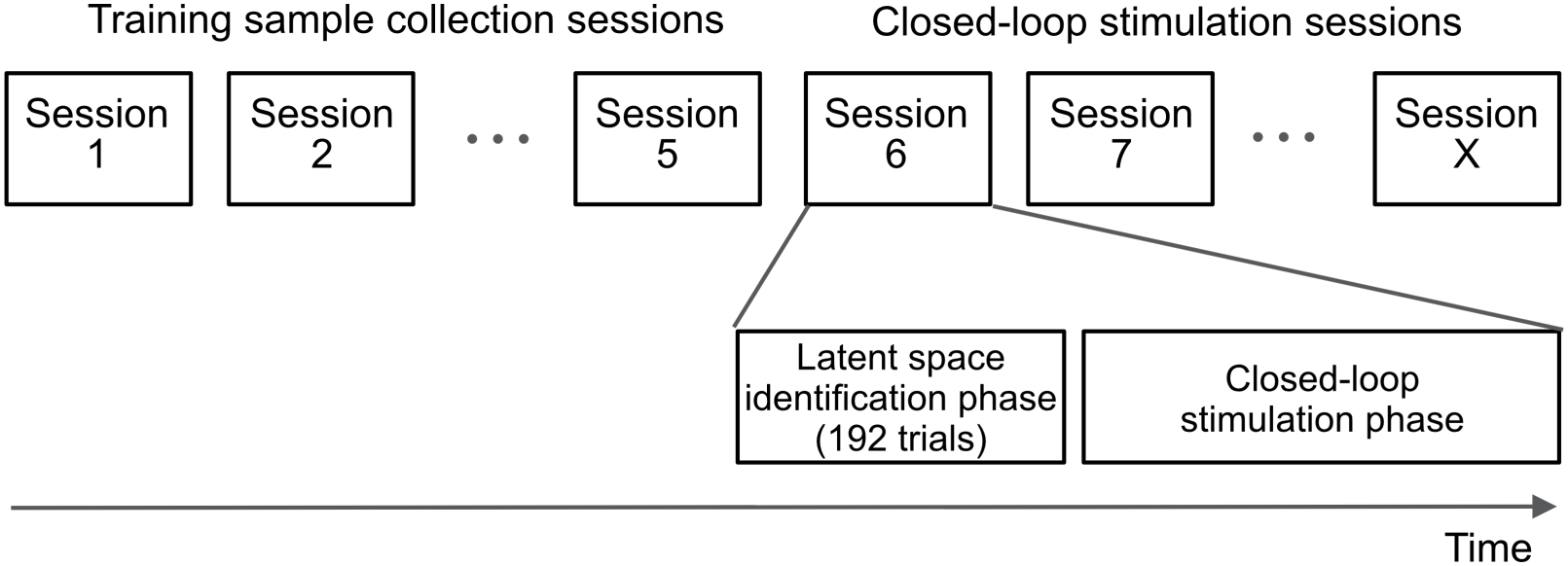
Experimental session structure. The experiments consisted of two types of sessions: training sample collection sessions (left) and closed-loop stimulation sessions (right). Training sample collection sessions were conducted first to obtain stimulation-response samples for training predictive models, which were subsequently used during the closed-loop stimulation sessions. Closed-loop stimulation sessions were further divided into two phases: a latent space identification phase and a closed-loop stimulation phase. The latent space identification phase consisted of 192 correct trials where the monkey correctly performed an eye movement to the remembered location, followed by the closed-loop stimulation phase, whose number of trials varied across sessions.

**Fig. S9:**
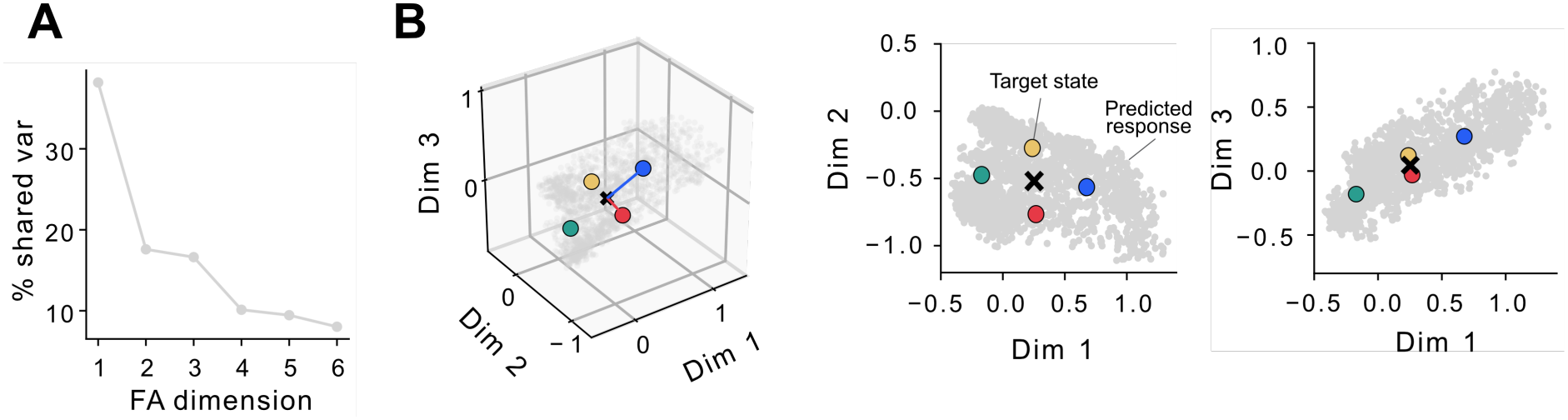
Example target states for closed-loop stimulation. In each closed-loop brain stimulation session, four target states were defined within the identified FA latent space. (A) The target states were defined in the top three FA dimensions capturing the greatest shared variance of the recorded spiking activity in the reference session. For the example session, these three dimensions explained 72.4% of the shared variance. (B) The trained CNN model (Fig. S2B) was first used to predict latent neural responses for all possible *µ*Stim configurations (gray dots). PCA was then applied to these predicted responses to identify the two dominant directions of variation (red and blue lines), and the four target states (colored dots) were defined at 1 standard deviation for this set of target states along the two principal component axes. Crosses indicate the mean predicted response across all configurations. This procedure defined diverse target states predicted to be reachable using the available *µ*Stim configurations.

